# Contact-gated Jacobians identify functionally coupled residues in proteins

**DOI:** 10.64898/2026.12.01.770575

**Authors:** Yingxiang Ma, Allison S. Walker

**Affiliations:** Department of Biological Sciences, Vanderbilt University, VU Station B, Box 35-1634, Nashville, TN 37235, United States; Department of Chemistry, Vanderbilt University, 1234 Stevenson Center Lane, Nashville, TN 37240, United States; Department of Pathology, Microbiology, and Immunology, 1211 Medical Center Drive, Vanderbilt University Medical Center, Nashville, TN 37232, United States

## Abstract

Residues that are distant in a protein’s sequence can come together in its folded structure to form functional sites. Identifying these residues from sequence could aid the interpretation of sequence variation and the design of experiments, yet it remains a challenging problem. A particular challenge is identifying allosteric sites and the residues through which they communicate with the orthosteric site. Protein language models provide residue couplings from which candidate groups of functionally coupled residues, termed sectors, can be extracted. These couplings alone, however, do not require a sector’s residues to form a connected network in the folded protein. Here, we introduce a contact-gated Jacobian that combines mutation-response couplings from ESM-C with contacts predicted by OpenFold3. The gate increases the weights of contacting residue pairs while retaining noncontacting couplings and requires no additional training. Across the 70 assay datasets used to select the gating strength, gating increased mean curated functional-site enrichment from a z-score of 2.17 to 2.91 and exceeded sectors derived from contacts alone. The improvement replicated in a held-out panel of 24 proteins with fixed hyperparameters, where mean enrichment rose from 4.18 to 5.00. Curated-site and structural-coherence gains exceeded those from all 100 shuffled-contact realizations. Gated sectors were enriched for catalytic and ligand-binding sites and showed greater within-sector connectivity than ungated sectors. Sectors derived from contact-gated conservation and contact-gated ESM-C couplings did not differ detectably in curated functional-site enrichment, leaving no demonstrated advantage for Jacobian-specific pairwise information. Gating did not improve a graph-bridging proxy for allosteric conduits in the eight-chain panel. These results support predicted contact geometry as a useful constraint for identifying candidate functional cores. Such cores may help prioritize residues for experimental characterization.

## 1 Introduction

Identifying the residues that support a protein’s function often requires extensive experimental characterization. This is especially difficult for allosteric ligand-binding pockets, which can be widely separated in sequence and space from a catalytic site. Computational methods that locate such residues could help us understand protein function and prioritize experiments. Statistical coupling analysis (SCA), introduced by Lockless and Ranganathan, uses conservation and correlated variation across related protein sequences to identify groups of residues that may act together in protein function. Mutation experiments confirmed energetic coupling between a binding-site residue and predicted partners, including distant positions [1]. Subsequent work identified protein sectors, groups of coevolving residues associated with structural connectivity and distinct biochemical properties [2]. A deep mutational scan of the PDZ domain later found that sector positions were more sensitive to substitution than positions outside the sector [3].

Interpreting SCA sectors requires distinguishing the contribution of conservation at individual positions from that of correlations between positions. SCA combines conservation and correlations between positions in a multiple-sequence alignment [4], so functional enrichment can reflect either contribution. Comparing its sectors with conserved positions tests whether pairwise correlations improve the identification of functional residues. In a reanalysis focused largely on proteins with a single sector, conservation alone gave functional predictions comparable to those from SCA [5]. This leaves open whether methods that model pairwise sequence constraints more directly can identify functional residues beyond what conservation provides.

Protein language models learn sequence constraints from large collections of proteins, and their representations carry information predictive of structure and mutational effects [6]. The categorical Jacobian probes these constraints by measuring how a substitution at one position changes the model’s predicted amino-acid preferences at other positions [7]. The responses form a residue-residue coupling matrix from which candidate sectors can be extracted. Although sectors are expected to form physically connected networks of residues, this construction does not impose spatial connectivity. Structural information could therefore help guide the identification of sectors from protein language models. Structure prediction now makes that spatial information available for many proteins without an experimental structure [8, 9]. Earlier evolutionary-trace work showed that using the spatial organization of evolutionary importance can improve functional-site identification [10]. Conservation has also been combined with spatial neighborhoods and structure-derived cavities to predict functional sites [11, 12]. The contact geometry of a binding pocket could similarly help concentrate a language-model coupling on the residues that form the site.

We combine categorical Jacobian couplings from ESM-C [13] with contacts predicted by OpenFold3 (OF3) [14]. The resulting contact gate increases the weights of contacting residue pairs while retaining couplings between noncontacting residues, with no additional model training. Retaining these couplings preserves relationships between residues that do not directly contact one another, which could help identify larger groups of functionally related residues. We ask whether this operation improves functional-site recovery, with spatial coherence as a consistency check. The ungated Jacobian and contacts alone provide baselines for the combined method, while shuffling contact positions at fixed contact count isolates the role of the specific geometry. We also compare alternative couplings under the same gate, including one whose entries are products of the two positions’ conservation scores. This construction contains no pair-specific term before gating, allowing us to ask whether the functional gain requires pairwise information from the Jacobian.

The gated Jacobian improved curated functional-site enrichment over both inputs and raised sector enrichment among mutation-sensitive positions over the ungated Jacobian in deep mutational scanning (DMS). Its sectors were also more spatially coherent than those of the ungated Jacobian. The curated-site and structural gains exceeded those from all 100 shuffled-contact realizations, whereas the DMS gain did not significantly exceed the shuffled gains. Under the same gate, the gated Jacobian exceeded SCA, Potts [15], ProteinMPNN [16] and ESM-C attention [17] couplings in matched comparisons of curated-site enrichment, while gated mutual information showed no significant difference from the ungated Jacobian baseline. Contact-gated conservation did not differ detectably from the gated Jacobian on curated sites or DMS, leaving no demonstrated advantage for Jacobian-specific pairwise information on these benchmarks. The sectors preferentially recovered catalytic and ligand-binding regions, and the curated-site gain over the ungated Jacobian replicated in a held-out protein panel with all hyperparameters held fixed.

## 2 Results

### 2.1 Four axes for testing whether a sector captures functionally coupled residues

Our aim is to identify groups of amino acids that are functionally coupled, meaning residues that act together to support a protein’s function. Such groups, commonly called sectors [2], cannot be read off a protein directly. Any method that proposes them must be evaluated by asking whether the residues it selects exhibit the expected properties of a functionally coupled group. A set of residues can form a compact physical unit while carrying no functional signal, or be enriched for function while being spatially scattered. We therefore evaluated sectors on four axes, each testing a different property expected of a functionally coupled group.

Structural continuity asks whether a proposed sector forms a compact physical unit in the folded structure, quantified as the z-scored Cα contact density of a sector’s residues relative to random residue sets of matched size (density_z). Curated functional-site enrichment asks whether those residues fall on annotated functional positions, using active-site, binding-site, general-site, and DNA-binding features compiled from UniProt [18], and so provides a functional read-out scored against annotations rather than against the predicted contact geometry the method uses. DMS function asks whether those residues are the ones where mutations have the largest measured effects, scored as the enrichment of sector residues among the most sensitive positions in DMS experiments. Long-range coevolution (coev_z_long) asks whether sector residues covary across evolution at large sequence separation, measured as average-product-corrected mutual information [19] in an alignment and averaged only over residue pairs more than 12 positions apart. This emphasizes sequence-distant covariation rather than local contacts.

The framework was applied to sectors derived from pairwise measures of dependence between sequence positions. Our primary measure is the ESM-C categorical Jacobian, which records how the model’s predicted amino-acid preferences at every position change when another position is substituted [7]. The resulting matrix describes positional dependencies inferred from a single sequence. All methods were evaluated using the same scoring procedure within each axis. Each ProteinGym assay dataset was treated as an evaluation unit. The curated functional-site comparison included 70 datasets from 54 UniProt accessions.

### 2.2 The ESM-C Jacobian sectors lead on curated-site and DMS enrichment

We compared ESM-C categorical Jacobian sectors with sectors derived from SCA [1, 4] and from the OF3 pair-representation coupling. The ESM-C Jacobian and OF3 couplings were read through a common eigendecomposition and loading threshold. For both methods, we retained the five leading eigenvectors. Each eigenvector defined a sector containing residues whose absolute loadings were more than 1.5 standard deviations above the mean absolute loading. No independent component analysis (ICA) was applied to those two couplings. SCA instead retained its standard selection of significant eigenvectors followed by its ICA read-out. On the two functional axes, the ESM-C Jacobian was the clear leader. Mean curated functional-site enrichment was 2.17 for the ESM-C Jacobian, compared with 0.45 for SCA and

0.25 for OF3, and it led on DMS function as well. The ESM-C Jacobian sectors captured catalytic and binding residues, and the positions at which mutations matter, better than the SCA or OF3 sectors.

We also compared three alternative ESM-C representations or grouping procedures. These were Louvain community detection [20] run on the Jacobian coupling graph instead of a spectral partition, sectors read from the ESM-C attention maps rather than from the Jacobian, and features from a sparse autoencoder that we trained on ESM-C representations, motivated by the approach of InterPLM [21]. None had a higher mean curated-site enrichment z-score than the Jacobian eigenvector sectors, and each was significantly lower in paired comparisons, at 0.39 against 2.17 for Louvain communities (P = 1.0 × 10^−7^, n = 70), 0.39 against 2.20 for attention-map sectors (P = 4.1 × 10^−6^, n = 65) and −0.85 against 2.20 for sparse-autoencoder features (P = 5.8 × 10^−8^, n = 65).

This advantage did not carry over to the other two axes. The structure-based sectors were far more structurally coherent than the language-model sectors, but gained no advantage in function. SCA scored highest on long-range coevolution, although this comparison is partly circular because SCA and the evaluation metric derive from the same alignment, and the signal is also partly phylogenetic.

These results identify the ESM-C Jacobian as having the highest mean curated-site and DMS enrichment of the three methods in Table 1 and show that high structural coherence alone does not guarantee functional enrichment. They also indicate where a further gain might come from. Because functional sites tend to be spatially compact, structural information could sharpen the language model’s functional signal if it were supplied as an input rather than treated as the property to be maximized.

**Table 1.** Sector quality across the four evaluation axes for the three benchmarked methods. Bold marks the leading method on each axis. The ESM-C Jacobian had the highest mean scores on the two functional axes. OF3 had the highest structural-continuity score, and SCA had the highest long-range-coevolution score. SCA and the coevolution metric use the same alignment. The OpenFold3 row here and the bar labeled OpenFold3 contacts in Figure 2 are different objects. This row is the coupling taken from the OF3 model, whereas that bar reads sectors from the eigenvectors of OF3’s predicted Cα contact adjacency matrix. They are scored separately and their values are not interchangeable. Each column is scored on the assay datasets all three methods cover on that axis. Coverage is 70 for curated functional sites, 158 for DMS function, 128 for structural continuity and 194 for long-range coevolution. Table S3 reports the corresponding 95 percent bootstrap confidence intervals of the means. The paired comparisons reported in the text compare methods within the same assay datasets.

| **Method** | **Curated functional-site enrichment (z)** | **DMS function (odds ratio)** | **Structural continuity (density_z)** | **Long-range coevolution (coev_z_long)** |
|---|---|---|---|---|
| SCA | 0.45 | 2.28 | 1.07 | **9.91** |
| ESM-C Jacobian | **2.17** | **3.50** | 2.33 | 6.29 |
| OpenFold3 | 0.25 | 2.26 | **4.76** | 4.08 |

### 2.3 Contact gating improves curated-site enrichment and structural coherence over the ungated Jacobian

Because annotated functional sites tend to occupy compact, spatially contiguous regions, we tested whether predicted contacts could concentrate Jacobian sectors around those sites. We gated the ESM-C categorical Jacobian coupling with the contacts predicted by OF3, up-weighting the coupling between any two residues that are also predicted to lie in spatial contact. Writing the coupling as J and the predicted contact map as C, the gated coupling is J ⊙ (1 + αC), with the gating strength set to α = 5 (Figure 1a). The integrated method, which we call the contact-gated Jacobian, combines the ESM-C Jacobian with the OF3 contact map and requires no additional training.

**Figure 1.**
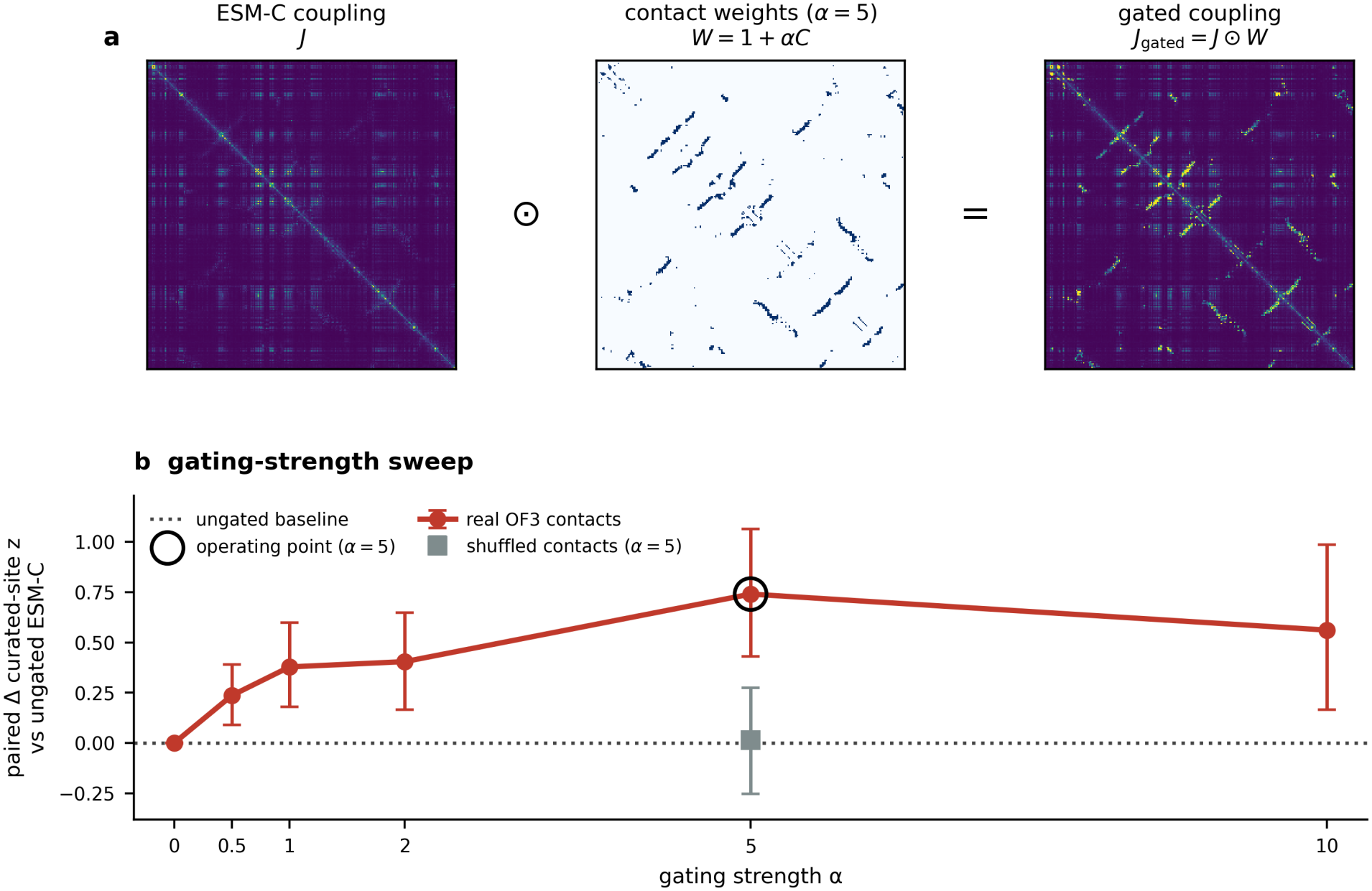
The soft gate and the choice of gating strength. (a) Contact gating illustrated for carbonic anhydrase II using its ESM-C coupling and OF3-predicted contact map. The map contains 720 contact pairs, 74 percent of which join residues more than 12 positions apart in sequence. (b) The paired change in curated functional-site z relative to ungated ESM-C for every gating strength scored, with 95 percent bootstrap confidence intervals, together with one fixed shuffled-contact realization at the operating point.

The gating strength did not require precise tuning. Every soft gate from α = 0.5 to α = 10 improved curated enrichment over the ungated baseline, with all bootstrap confidence intervals excluding zero and the largest observed gain at α = 5 (Figure 1b). The hard-mask control, which keeps couplings only between contacting residues and sets the rest to zero, produced a positive mean change, but the difference was not significant at paired P = 0.19. The improvement was robust across most read-out settings. With the gating strength fixed, we varied the loading cutoff from 1.0 to 2.0 standard deviations above the mean absolute eigenvector loading and the number of eigenvectors retained to define sectors among 1, 2, 3, 5, 8 and 10. The gated sectors exceeded the ungated baseline at paired Wilcoxon P below 0.05 in 23 of the 30 combinations. The seven nonsignificant settings comprised all five single-eigenvector settings, the two-eigenvector setting at the strictest loading cutoff, and the ten-eigenvector setting at a cutoff of 1.25 standard deviations. Figure S1b shows the numbers of selected residues and recovered curated functional-site residues at a cutoff of 1.5 standard deviations. We kept five eigenvectors to define the ESM-C and OF3 sectors, fixed in advance of this check (Figure S1).

We evaluated its sectors on the same four-axis benchmark, with methods scored identically within each axis and paired on the same assay datasets, and asked whether gating could recover structural coherence without giving up the functional signal that contacts-only sectors lacked. At α = 5, the contact-gated Jacobian increased mean curated functional-site enrichment from a z of 2.17 to 2.91 (paired Wilcoxon P = 2.3 × 10^−5^, Figure 2). Because α was selected using these outcomes, this comparison describes performance on the selection set. Section 2.5 evaluates replication on held-out proteins with all parameters fixed. Sectors extracted from OF3 contacts alone reached a z of 0.91, the lowest of the three and below the ungated coupling. The advantage over both the ungated Jacobian and contacts-only sectors remained when assay-level scores were averaged within each of the 54 UniProt accessions. The improvement is consistent with combining the Jacobian signal and structural information rather than with structural information alone. The gated Jacobian also improved on the DMS function task, with the odds ratio rising from 3.14 to 3.69 across the 152 assay datasets that every method in the comparison covers (paired Wilcoxon P = 0.0053). The effect was heterogeneous across assay datasets. The median paired change was +0.08 and 53.9 percent of assay datasets improved. A minority of large gains substantially influenced the mean. The gain was not specific to defining sensitivity from absolute scores. When sensitivity was instead defined as minus the mean score at a position, minus the median score, or the fraction of a position’s substitutions in the assay’s lowest quartile, the paired improvement in odds ratio was 0.90, 0.77 and 0.86, against 0.55 for the definition above, with unadjusted paired Wilcoxon P below 0.0001 in each case, and 65 to 67 percent of assay datasets improved. Structural continuity rose in parallel, from a density_z of 2.33 to 6.60, but we read this as a consistency check rather than an independent result, since a gate built from contacts is expected to raise a contact-based score.

**Figure 2.**
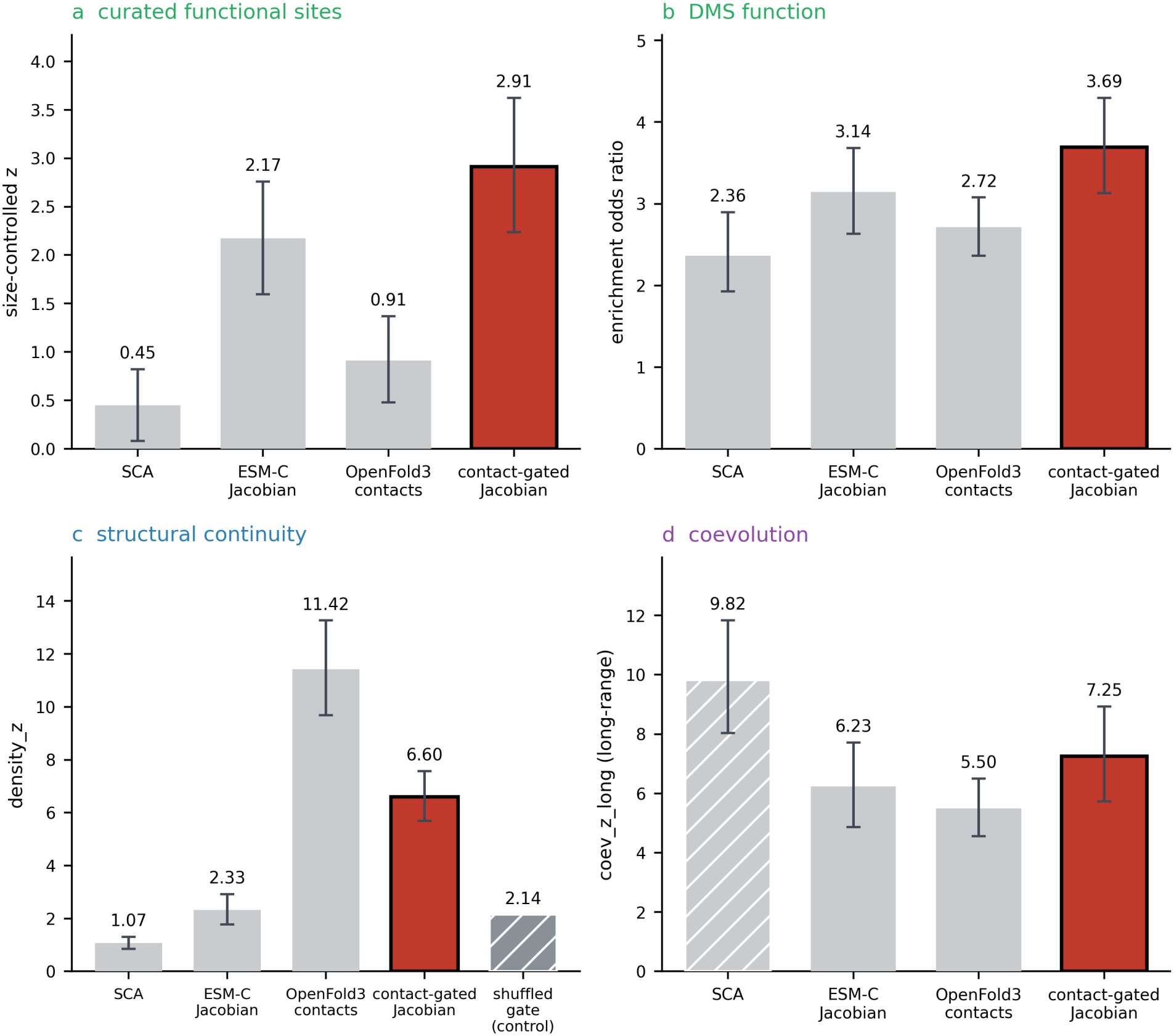
The contact-gated Jacobian is compared with SCA, the ungated ESM-C Jacobian, and sectors extracted from OpenFold3-predicted contacts. Bars show means with 95 percent bootstrap confidence intervals. The shuffled-gate control in (c) is shown without an interval. Within each panel, all four methods are evaluated on the same assay datasets, with 70 assay datasets in (a), 152 in (b), 128 in (c), and 196 in (d). The absolute DMS and coevolution values in (b) and (d) should not be compared directly with those in Section 2.2 because the four-method cohorts here differ from the three-method cohorts there. (a) and (b) measure functional performance, and (c) and (d) provide structural and evolutionary consistency checks. The shuffled-contact control in (c) tests whether the structural gain depends on the specific OF3 contact geometry. SCA is hatched in (d) because both its coupling and the evaluation axis are derived from the same alignment, making that comparison circular.

To test whether each gain depended on the real spatial arrangement of the contacts rather than on simply up-weighting the same number of coupling entries, we repeated the procedure with contact maps that preserved the number and symmetry of the contacts but randomized their positions. Figures 1b and 2c show one seeded shuffled-contact realization. A sensitivity analysis repeated the shuffle with 100 independent seeds per assay dataset. The seeded shuffle left curated enrichment essentially unchanged, a change of about +0.02 at P = 0.38. At the class level, the curated-site gain appeared in four of the six protein classes, while the seeded shuffled realization stayed near zero in every class (Figure S2). That shuffle also returned structural continuity to 2.14, essentially the 2.33 baseline, whereas the real contacts raised it to 6.60 (Figure 2c). Across the 100 realizations, the real curated-site gain exceeded every shuffled gain on the 70 assay datasets scorable throughout (empirical P = 0.0099). The real structural-coherence gain also exceeded every shuffled gain on the 127 assay datasets scorable throughout, at empirical P = 0.0099. The DMS axis differed. Among the 150 assay datasets scorable in every realization, 17 of the 100 shuffled geometries matched or exceeded the real mean gain, giving an empirical P = 0.18. The shuffled-contact comparison supports a role for the specific OF3 geometry in the curated-site and structural-coherence gains, whereas the DMS gain did not significantly exceed gains obtained with shuffled contacts.

### 2.4 Effects of coupling and contact-map choice

To determine what each input contributes to functional enrichment, we varied the coupling and the contact map separately. We first varied the coupling while holding the gate and the read-out fixed, replacing the ESM-C Jacobian with alternative couplings under the same OF3 contacts (Figure 3). The first alternative carried no pair-specific interaction term. Each position was given a single conservation score from the alignment, and the coupling between two positions was set to the product of their two scores. With the same contact gate, conservation reached a mean curated functional-site enrichment z of 2.80 and exceeded the ungated ESM-C Jacobian at paired P = 0.03. The gated Jacobian reached 2.91. The paired difference from the gated Jacobian was −0.11 (95 percent confidence interval −0.63 to 0.39, P = 0.98) across the 70 assay datasets. These results show that a per-position conservation signal can reach enrichment not detectably different from that of the gated Jacobian when combined with the OF3 contact gate, without a pair-specific interaction term in the coupling. The contact-gated conservation coupling also showed no significant paired difference from the gated Jacobian on DMS function, at odds ratios of 3.81 against 3.50 at P = 0.94 on a common cohort of 154 assay datasets, on which the gated Jacobian’s mean is lower than the 3.69 reported for the 152-dataset cohort in Section 2.3. The difference also remained nonsignificant under the three alternative definitions of sensitivity described in Section 2.3, with unadjusted paired P from 0.16 to 0.70. Structural continuity and long-range coevolution do not provide independent tests of Jacobian-specific pairwise information: the gate supplies contact geometry, while the conservation scores and the coevolution metric derive from the same alignment. Shared conservation and phylogenetic structure can raise the coevolution axis without establishing a learned pairwise coupling, limiting its value as an independent test.

**Figure 3.**
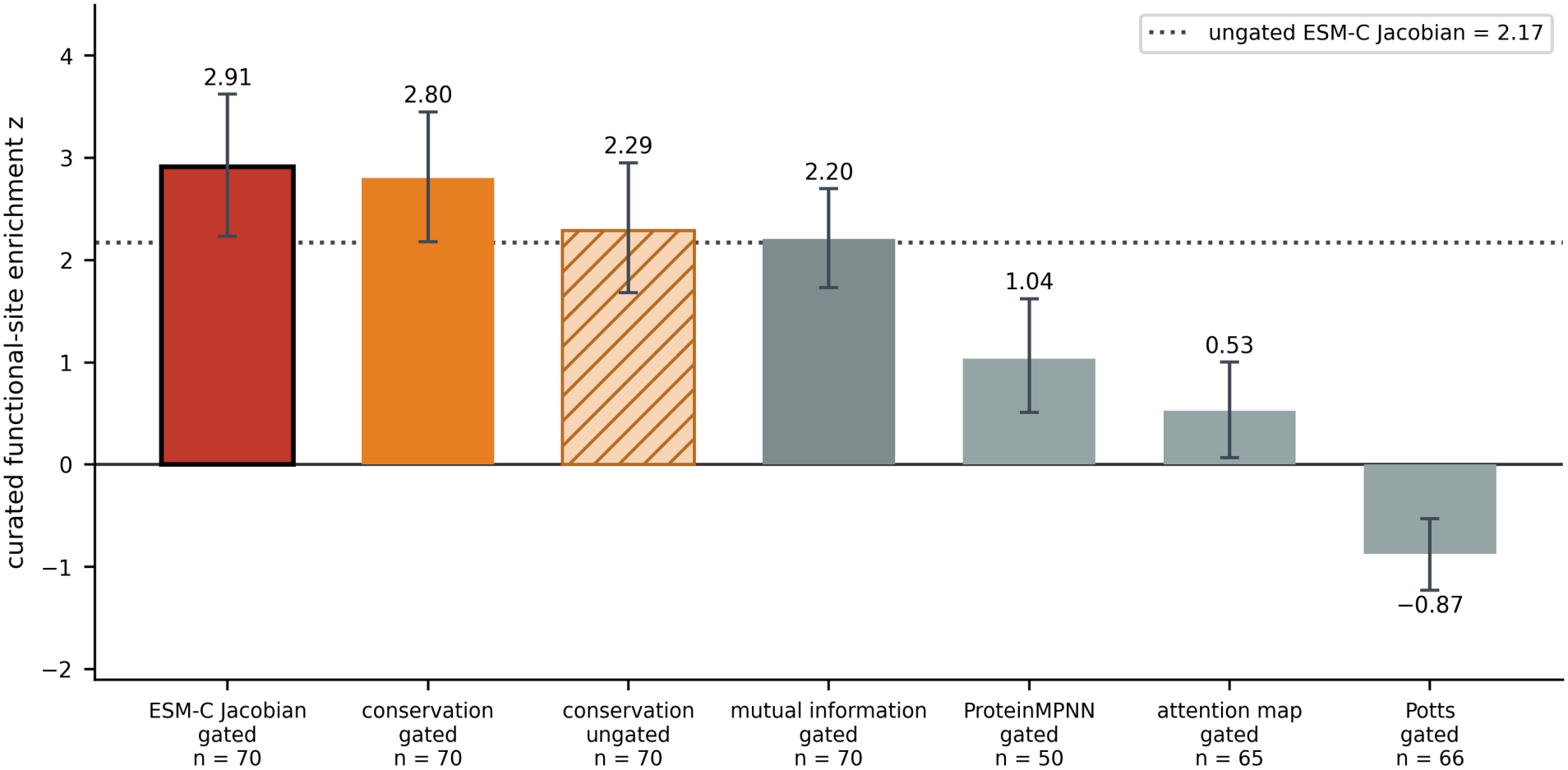
Curated functional-site enrichment for alternative couplings under the same read-out. Solid bars use the OF3 contact gate, the hatched bar shows ungated conservation, and the dotted line marks the ungated ESM-C Jacobian baseline. Bars show means with 95 percent bootstrap confidence intervals, and labels give sample sizes. The dotted baseline and gated-Jacobian bar summarize the 70-dataset cohort. Matched gated-Jacobian comparisons for smaller-cohort bars are reported in the text. Neither ungated conservation nor gated mutual information differed significantly from the ungated ESM-C baseline, with paired P = 0.20 and P = 0.91, respectively.

Gated mutual information had a mean enrichment 0.03 above that of the ungated Jacobian, with no significant paired difference. It was lower than the gated Jacobian by 0.71 at an unadjusted P of 0.025. Using the common eigenvector read-out, gating the SCA coupling with the same contacts raised its curated z from 0.39 to 0.64, with a median paired increase of 0.33. On the same 69 assay datasets, the gated Jacobian reached 2.88. The contact gate improved SCA only modestly and did not close the gap to the Jacobian. The gated Potts and gated ProteinMPNN couplings both performed substantially worse. Gated with the same contacts, a mean-field Potts coupling from direct-coupling analysis [15] had a negative mean curated-site enrichment. Its curated z of −0.87 fell 3.96 below the gated Jacobian at P = 7 × 10^−10^ on the 66 assay datasets a Potts model could be fitted to. The gated ProteinMPNN coupling also performed worse. Its curated z was 1.04 across the 50 assay datasets with a generated alignment, compared with 3.22 for the gated Jacobian on the same assay datasets. The gated ESM-C attention coupling also performed poorly, reaching a curated z of 0.53 compared with 3.04 for the gated Jacobian on the same 65 assay datasets.

We then replaced OF3 contacts with contacts predicted by single-sequence ESMFold2 [22]. The ESMFold2 contact gate also improved curated-site enrichment over the ungated Jacobian. Across the 70 curated assay datasets, the median paired difference in curated z between the ESMFold2 gate and the ungated Jacobian was 0.52 (paired Wilcoxon P = 7.8 × 10^−4^). Mean enrichment was 0.16 higher with the OF3 gate than with the ESMFold2 gate (95 percent bootstrap confidence interval for the mean paired difference, −0.01 to +0.35, paired Wilcoxon P = 0.12). This comparison did not establish a difference between the two gates, and it was not an equivalence test. At each of the five tested gating strengths, from α = 0.5 to α = 10, the mean paired gain of the ESMFold2 gate over the ungated Jacobian was positive and its 95 percent bootstrap confidence interval excluded zero. The largest observed mean gain was at α = 10. With the original ESMFold2 contact maps, which also retained residue pairs up to three positions apart in sequence, the median paired difference over the ungated Jacobian was 0.71 (paired Wilcoxon P = 0.0061), mean enrichment was 0.17 higher with the OF3 gate (95 percent bootstrap confidence interval −0.21 to +0.56, paired Wilcoxon P = 0.55), and the mean gain was again positive with an interval excluding zero at each of the five gating strengths. OF3 retrieves a multiple-sequence alignment during inference and ESMFold2 has no alignment pathway. Across the 107 benchmark assay datasets whose experimental structures allowed contact comparison at sequence separations of at least 24 positions, mean contact F1 was 0.74 for OF3 and 0.68 for ESMFold2. In the 35-dataset subset that also carried a gate score, the corresponding means were 0.731 and 0.734 (0.731 and 0.732 with the original ESMFold2 maps). Both predictors supplied gates that improved curated-site enrichment over the ungated Jacobian. Their relative performance remains uncertain.

### 2.5 The effect replicates on a held-out panel

We then asked whether the result generalized beyond the proteins used to select the fixed hyperparameters. We evaluated a held-out panel of 24 proteins spanning six functional classes, listed in full in Table S1. It had no accession overlap with the hyperparameter-selection set, and all hyperparameters were held fixed. The contact-gated Jacobian improved curated functional-site enrichment over the ungated Jacobian. The z rose from 4.18 to 5.00 at a paired P of 0.0025 and exceeded the contacts-only value of 2.30 (Figure 4a, b). The mean gain was positive in all six functional classes. Because the panel was selected by accession rather than by sequence identity, six of its proteins have a close relative in the selection set, sharing 37 to 94 percent identity over 89 to 100 percent of the held-out sequence in local alignments (Section 4.7). In a post hoc sensitivity analysis excluding these six, the gain was 1.07 (95 percent confidence interval 0.42 to 1.80, P = 0.0016, n = 18). The effect is therefore not specific to the proteins used for hyperparameter selection or to their close relatives, although more distant homologs were not excluded.

**Figure 4.**
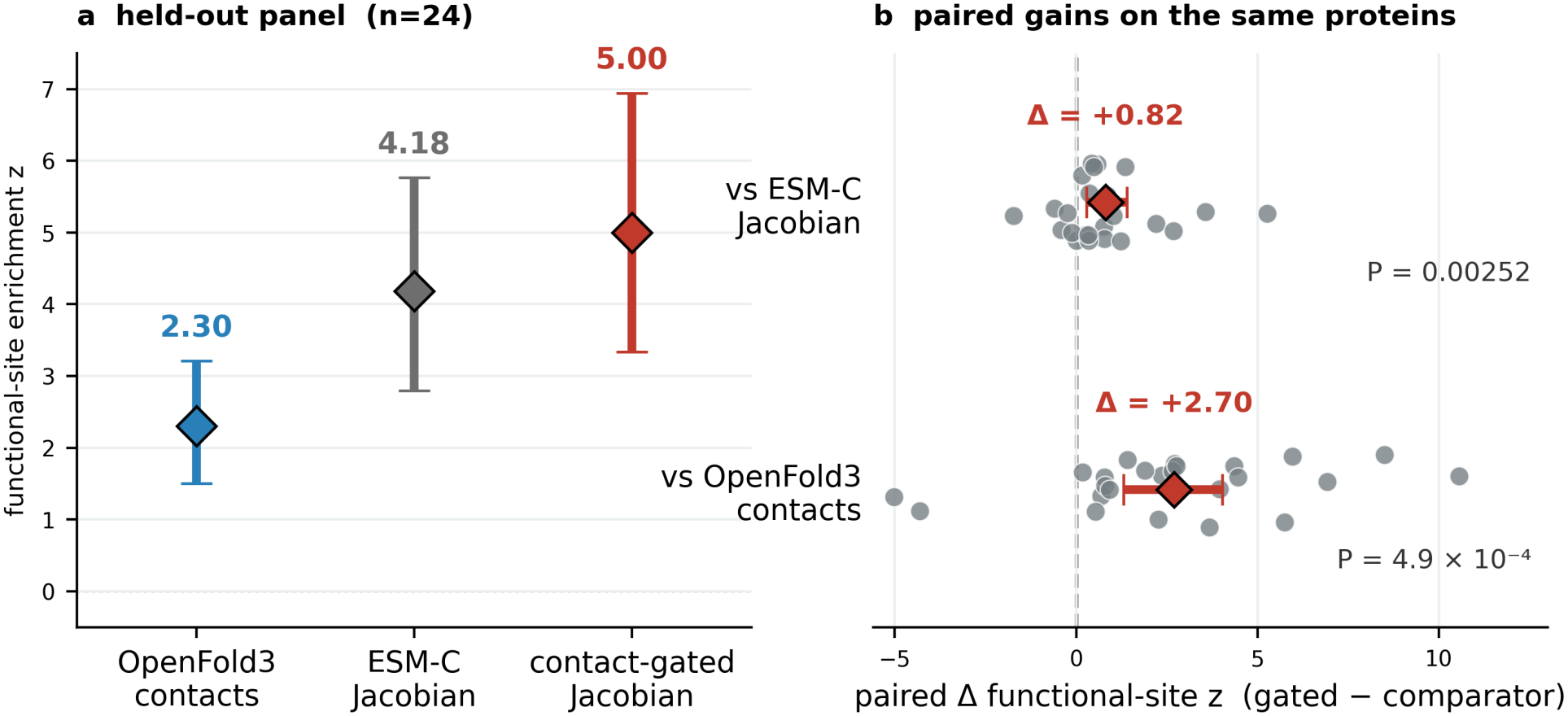
Replication on a 24-protein held-out panel with no accession overlap with the hyperparameter-selection set and with the gating strength and both readout parameters frozen. Diamonds show means, and error bars show 95 percent bootstrap confidence intervals in both panels. (a) Mean functional-site enrichment for the ungated ESM-C Jacobian, contacts-only sectors and the gated method. (b) The paired gain of the gated method over each comparator on the same proteins. Gray points each represent one protein, and the dashed vertical line marks no difference. P values are from paired Wilcoxon tests.

### 2.6 The sectors concentrate on spatially coherent catalytic and ligand-binding regions

We compared gated and ungated sectors across curated functional-site categories. These category analyses were exploratory, and their P values are unadjusted. Enrichment for small-molecule binding sites rose from a z of 2.41 to 3.33 at paired P = 2.3 × 10^−7^. Enrichment for catalytic active sites rose from 1.66 to 2.04 at paired P = 0.0031 (Figure 5a).

**Figure 5.**
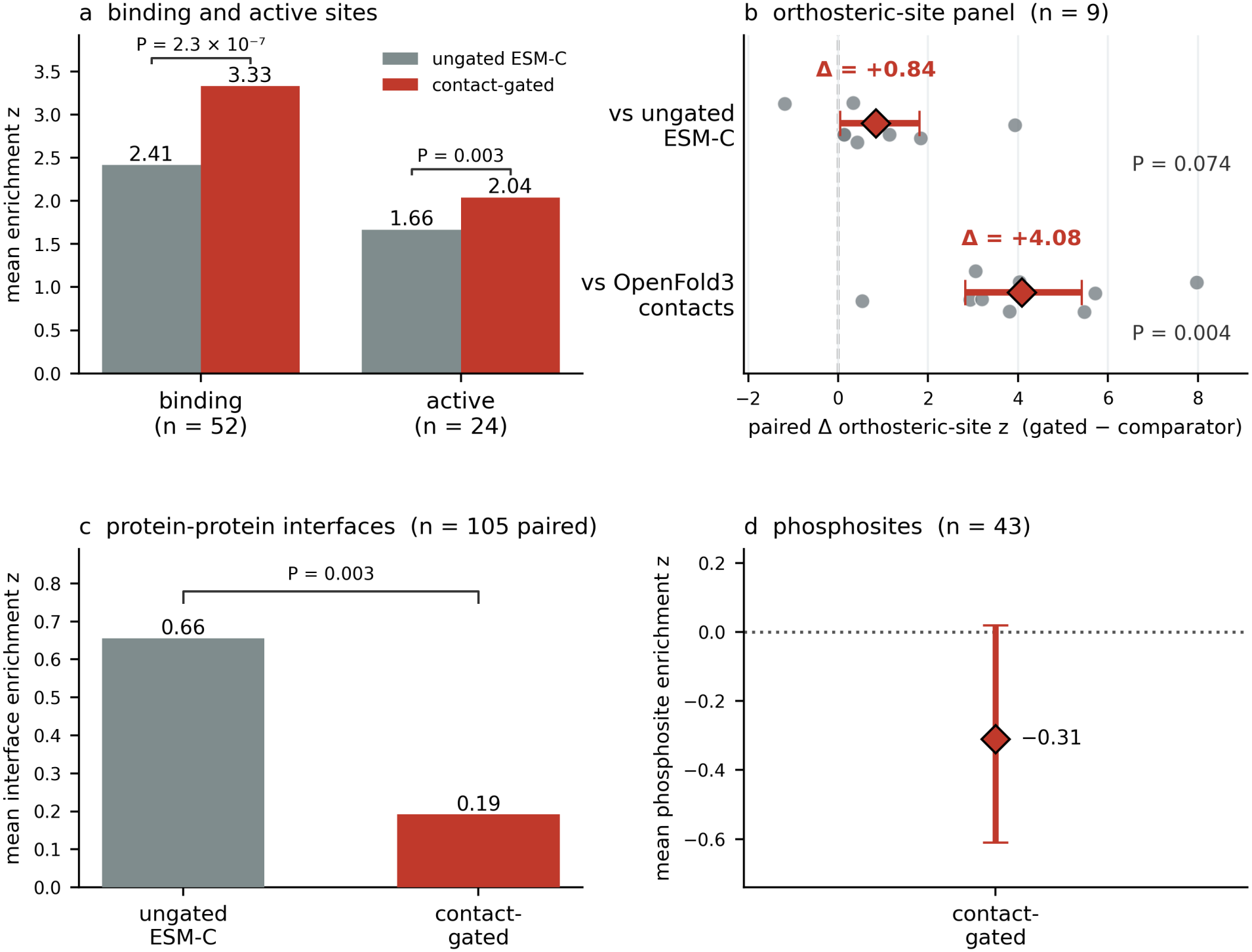
Functional-site categories and focused orthosteric-site validation. (a) Mean enrichment z for small-molecule binding sites and catalytic active sites in 52 and 24 paired assay datasets, respectively. Paired Wilcoxon P values are shown for both categories. (b) Paired orthosteric-site enrichment for the nine protein chains carrying active-site annotations in a hand-curated ten-chain panel of classical model systems. Each point is one chain. Diamonds are mean paired differences with 95 percent bootstrap confidence intervals, and P values are from paired Wilcoxon tests. (c) Mean protein-protein interface enrichment z in 105 paired assay datasets, with the displayed paired Wilcoxon P value. (d) Mean phosphosite enrichment z across 43 assay datasets. The diamond marks the mean, the error bar shows its 95 percent bootstrap confidence interval, and the dotted line marks zero enrichment.

To test the method on a more specifically defined functional target, we used the nine protein chains carrying active-site annotations from a hand-curated ten-chain panel of classical model systems. Orthosteric sites were defined as active-site residues and residues that contact a substrate, cofactor, or primary ligand in the same pocket. This definition excludes the broader mixture of UniProt annotations used for the other panels. Predictions and scores were recomputed for this panel with all parameters fixed. The curated orthosteric-site z was 4.68, compared with 3.84 for the ungated baseline and 0.60 for contacts-only sectors (Figure 5b). The gated sectors thus had greater observed enrichment than either the ungated Jacobian or contacts-only sectors. The difference from contacts-only sectors was significant (P = 0.004), whereas the difference from the ungated Jacobian was not (P = 0.074). The result is consistent with the sectors concentrating on orthosteric functional cores, but the small panel does not establish an advantage over the ungated baseline.

We also asked whether the sectors identify functional surface sites, including protein-protein interaction interfaces and phosphosites. Enrichment was lower in both categories than for catalytic and small-molecule-binding sites. Gating reduced interface enrichment from a baseline z of 0.66 to 0.19 (paired difference −0.46, 95 percent confidence interval −0.79 to −0.13, unadjusted P = 0.0029). Mean phosphosite enrichment for the gated sectors was z = −0.31, with a 95 percent interval from −0.61 to 0.02, which included zero (Figure 5c, d).

The weaker results for interfaces and phosphosites define the limits of the functional-site pattern described above. We examined whether the sectors trace allosteric communication or predict pairwise epistasis. The allosteric analysis showed no advantage over ungated ESM-C, and the matched epistasis analysis detected no association.

Across the nine protein chains with allosteric-site annotations, mean enrichment z-scores were modest for both methods: 0.98 for the gated sectors and 0.95 for the ungated ESM-C baseline (Table S2). The gated sectors bridged allosteric and active sites in three of eight chains on each graph. The panel-level count exceeded chance on both graphs. Ungated ESM-C bridged four chains on the OF3 graph and four on the ESMFold2 graph (Figure S3). With the original ESMFold2 contact maps, the gated sectors also bridged three of eight chains on the ESMFold2 graph and ungated ESM-C bridged six. Gating did not increase the number of chains satisfying this graph-bridging criterion relative to the ungated baseline.

In double mutants from DMS, a matched test controlling for sequence separation, burial, and single-mutant sensitivity detected no association, with a Cliff’s delta of 0.004 and a 95 percent interval from −0.09 to 0.11. The double-mutant-cycle panel contained no sector-internal pairs and was uninformative. Larger datasets did not resolve this coverage problem: despite the large number of measurements, coverage of distinct long-range residue pairs remained limited. In the mega-scale folding-stability data of Tsuboyama et al. [23], double-mutant measurements were concentrated at a few selected positions. Of 479 domains, 308 had no measurable long-range residue pair. The scarcity of distinct residue pairs limits a sector-level epistasis test. The full accounting is in Table S2.

We next assessed within-sector connectivity. Earlier structural-continuity comparisons measured contact density. Here, we measured the fraction of each sector contained in its largest connected component on an ESMFold2 contact graph and converted the per-protein average to a z-score against size-matched random sectors. ESMFold2 was not used to construct the OF3-gated sectors, so this evaluation uses a separate predicted geometry. Because the gate up-weights contacting residue pairs, higher connectivity on any contact graph is expected in part by construction, so, like density_z, these results are a structural consistency check rather than independent evidence.

The gated method reached a largest-connected-component z of 18.79 across 210 assay datasets, compared with 10.90 for the ungated baseline and 2.61 for SCA. Among the functional residues captured by the sectors, 64 percent fell within the largest component of their sector, compared with 45 percent for the ungated Jacobian and 23 percent for SCA. The same ordering was observed on experimental contact graphs, where the z was 10.70 for the gated method, 4.71 for the ungated Jacobian, and 1.54 for SCA across 160 assay datasets. With the original ESMFold2 contact maps, which also retained residue pairs up to three positions apart in sequence, the ESMFold2-graph z values were 17.91 for the gated method, 16.45 for the ungated Jacobian and 3.48 for SCA, and 73, 62 and 38 percent of captured functional residues fell within the largest component. Together, these results show greater within-sector connectivity alongside enrichment for catalytic and ligand-binding residues.

### 2.7 Four proteins illustrate the detected core and its limits

Four proteins from the held-out panel illustrate the recovery of catalytic and ligand-binding regions and the limits of the annotation-based score (Figure 6). We chose three proteins from different functional classes whose gated sectors were enriched for curated sites, with z-scores from 3.95 to 19.73, and one, ROMK, whose sectors were not, at −1.18. Each example shows the union of the protein’s five sectors. In the androgen receptor that union concentrates on a single functional region, recovering 54 of 78 annotated residues. In carbonic anhydrase II, the captured residues include the three zinc-coordinating histidines of the catalytic site. In cyclin-dependent kinase 2 the union recovers the ATP pocket and the catalytic machinery, including the catalytic lysine and the DFG aspartate. ROMK provides a contrasting case. In the ROMK potassium channel the union does recover the conduction pathway, covering five of the six selectivity-filter residues and nine of the twelve pore-forming helical residues, but UniProt annotates both as region-level features that the curated axis does not collect, so neither can count toward the score. ROMK’s curated score was based on nine residues annotated for cytoplasmic ATP binding or polyamine and magnesium gating. The sector union captured none of these residues, yielding an enrichment z of −1.18. The gated Jacobian sectors can capture likely functional residues that are not included among the UniProt annotations used in our enrichment score.

**Figure 6.**
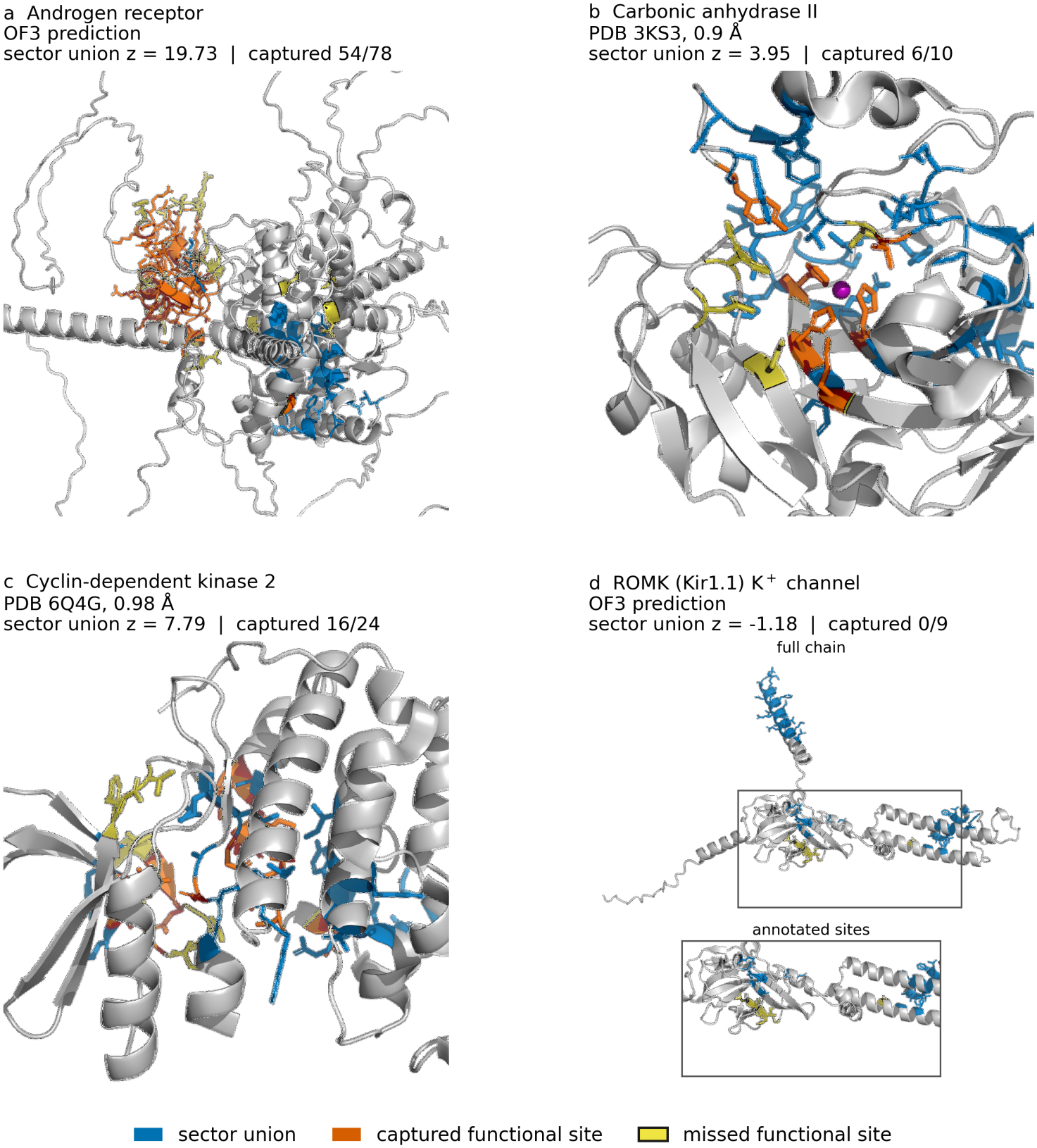
Four case studies from the held-out panel, each colored by the union of that protein’s five contact-gated sectors, with the functional-site residues the union captured and the ones it missed marked separately. Each panel states its own structure source. Carbonic anhydrase II and CDK2 are drawn on experimental structures, and the androgen receptor and ROMK on the OF3 prediction. Available experimental structures for the androgen receptor cover only the ligand-binding domain, at most 30 percent of the full-length sequence used for sector extraction, and no suitable experimental structure was available for ROMK. (a) to (c) use cropped views that retain surrounding chain context, including disordered regions in the androgen-receptor prediction. (d) shows the full ROMK prediction above a separate view of the boxed annotated-site region. Panels are independently framed and are not shown at a common scale. Enrichment ranges from 19.73 on the androgen receptor to −1.18 on ROMK.

## 3 Discussion

Protein sectors were introduced to capture the collective, coevolving groups of residues that carry biological function [1, 2], but no individual method in our benchmark led on both structural coherence and functional relevance. Here, the contact-gated Jacobian improved both properties relative to the ungated Jacobian. The improvement was obtained by softly up-weighting the ESM-C categorical Jacobian coupling with predicted spatial contacts, without additional model training. The gated sectors concentrate on annotated functional sites more strongly than the ungated Jacobian or contacts-only sectors, while showing greater spatial compactness than the ungated language-model sectors, although sectors from contacts alone remained more compact. The gating strength was selected on benchmark outcomes, and the result replicated on proteins outside that hyperparameter-selection set.

We varied the coupling and contact map while holding the read-out fixed. The shuffled-contact comparison supported geometry specificity for the curated-site and structural-coherence gains. Contact gates from both OF3 and ESMFold2 improved curated-site enrichment over the ungated Jacobian. Across the alternatives tested, contact-gated conservation reached functional enrichment that did not differ significantly from that of the gated Jacobian, whereas gated couplings derived from direct-coupling analysis [15] and ProteinMPNN [16] performed substantially worse. These comparisons show that functional enrichment can be obtained from either the Jacobian or per-position conservation when combined with a predicted contact map. The hard-mask control did not establish a gain, consistent with soft gating reweighting evidence rather than discarding it. Here, predicted structure serves as a prior for weighting a language-model coupling. The contact map alone scored below the ungated Jacobian on both functional axes and did not reproduce the functional enrichment of the gated method.

The sectors produced by this method preferentially recover spatially contiguous regions enriched in catalytic and small-molecule-binding residues. This is narrower than the original SCA conception of sectors, which were often not especially compact and appeared to connect a functional core to surface positions that modulate it through allosteric ligand binding [4]. Although allosteric sites motivated this work, the gated sectors preferentially recovered compact catalytic and ligand-binding regions and did not improve the graph-bridging proxy for allosteric conduits in the tested panel. Within that scope, gating adds little cost once the Jacobian and contact map have been computed. The method could help prioritize catalytic and ligand-binding residues or focus mutational scans in proteins with limited experimental annotation.

### 3.1 Limitations of the study

The method preferentially recovered compact catalytic and ligand-binding regions and performed less well on the surface-associated categories tested, where gating reduced interface enrichment in an exploratory, unadjusted comparison. Its present scope is narrower than that of a general functional-site predictor. The benchmark relies on curated UniProt annotations and inherits their coverage and biases. The DMS definition of sensitivity assumes that a score of zero marks wild-type-like behavior, which may not hold in every assay. In 22 of the 152 assays in the paired comparison, every single-mutant score had the same sign. The gated Jacobian still exceeded the ungated Jacobian under three definitions that avoid this assumption. In the 31 assays from the mega-scale stability study [23] the difference was not significant under any definition, and the comparison with shuffled contacts was not repeated under the new definitions. The pairwise epistasis analysis assumes that DMS scores are additive and that the wild type sits at zero in each assay, which was not checked assay by assay, so its null result does not exclude an association. We tested one language-model Jacobian and two structure predictors. Both tested structure predictors supplied gates that improved curated-site enrichment, but their relative performance and the relationship between prediction quality and gating performance remain uncertain. Other couplings and geometries remain untested. The shuffled-contact comparison supported geometry specificity for curated-site enrichment and structural coherence. The DMS gain did not significantly exceed the shuffled-contact gains. Double-mutant-cycle coverage was also sparse, with no measured residue pairs lying within the same sector. This prevented us from testing whether residues assigned to the same sector exhibit stronger energetic coupling than other residue pairs. The gated sectors also did not improve a graph-bridging proxy for allosteric conduits. The gated sectors did not show a detectable association with pairwise epistasis, and a performance advantage over contact-gated conservation remains to be demonstrated. Future work could test whether alternative geometry priors, including allosteric paths, predicted interfaces, or membrane topology, extend the method beyond compact cores, and whether couplings from other language models or fine-tuned representations improve epistasis detection and add predictive value beyond conservation.

## Acknowledgments

Research reported in this publication was supported by the National Institute of General Medical Sciences under award number R35GM146987. The content is solely the responsibility of the authors and does not necessarily represent the official views of the National Institutes of Health. We would also like to thank Vanderbilt’s ACCRE for computational resources.

## 4 Methods

### 4.1 Language and structure models

The primary coupling was computed from the ESM-C protein language model [13, 22] using the esmc_600m checkpoint in the EvolutionaryScale esm package version 3.2.3 [24, 25]. The ESM-C Jacobian and attention comparator used single query sequences. SCA, conservation, mutual-information, and Potts comparators used multiple-sequence alignments, while ProteinMPNN used a synthetic alignment of designed sequences. OpenFold3 [14, 26, 27] version 0.3.1 with checkpoint of3_ft3_v1.pt supplied the predicted structures for the primary contact gate. Its default inference pipeline used alignments retrieved from the ColabFold MMseqs2 server. For the geometry comparison, structures were predicted from single sequences with ESMFold2 [8, 22], using Biohub esm version 3.3.0 and weights biohub/ESMFold2.

### 4.2 ESM-C categorical Jacobian coupling

The coupling J between residues was obtained by applying the categorical Jacobian approach [7] to ESM-C. For a sequence of length L, each position was substituted in turn to each of the 19 alternative amino acids. We recorded the resulting changes in the model’s output logits at every other position. These values formed a fourth-order tensor indexed by the substituted position, the substituted amino acid, the output position, and the output amino acid. Let X denote the wild-type sequence and X(i→a) the sequence with position i substituted to amino acid a. The model’s output logit for amino acid b at position j is written as logit(j, b | ·). The tensor entry is J(i, a, j, b) = logit(j, b | X(i→a)) − logit(j, b | X). The coupling was computed from output logits, whereas the attention comparator used internal attention maps. The tensor was symmetrized so that the coupling from residue i to residue j equaled the coupling from j to i. We then took the Frobenius norm over the two amino-acid axes to obtain an L by L residue-residue coupling matrix. All substitutions were made on the wild-type sequence without masking.

### 4.3 OpenFold3 predicted contacts

The structural gate was a binary residue-residue contact matrix, denoted C, derived from the OF3 predicted structure. Each entry C_ij_ was 1 for a contacting residue pair and 0 otherwise. Two residues were defined as in contact when their Cα atoms lay within 8 Å, and trivial short-range contacts with a sequence separation of three or fewer positions were removed. The contact map was aligned to the ESM-C coupling using the canonical sequence, so that the two matrices shared a common residue indexing. For removing near neighbors from the predicted contact maps of both predictors, sequence separation was counted along the sequence supplied to the predictor, which was the sequence used for the ESM-C coupling. The ESMFold2 contact maps were first built as binary Cα contacts closer than 8 Å with only self-pairs removed, so, unlike the OF3 maps, they retained pairs three or fewer positions apart. For every primary ESMFold2 result reported here, including the ESMFold2 gate, the ESMFold2 evaluation graphs and contact accuracy, those pairs were removed and the ESMFold2-gated couplings were rebuilt. This removed a mean of 58.6 percent of the contacts per map across the 211 benchmark maps and 53.3 percent across the 10 allosteric-panel maps. Results with the original maps are reported as a sensitivity analysis. For contact accuracy, predicted contacts were then mapped to the experimental structure, and the minimum separations of 12 or 24 positions were applied to indices in that structure’s Cα coordinate array. Because the predictor input could omit canonical positions, some pairs removed as neighbors in the input sequence lay farther apart after mapping, so removing them changed contact accuracy slightly. The distance cutoff remained strict (closer than 8 Å) for ESMFold2 and inclusive (8 Å or closer) for OF3 and experimental structures. No Cα pair lay at exactly 8 Å in the 211 benchmark OF3 predictions or in the experimental structures of the 128 benchmark datasets used for contact accuracy. ESMFold2 coordinates were not retained, so ties could not be counted for ESMFold2. ESMFold2 structures were available for 211 benchmark assay datasets. The 70 datasets carrying curated functional-site annotations were used for the paired gate comparison, and contact accuracy against experimental structures was scored on the 128 benchmark datasets whose experimental structure passed the structure-quality filter also used for structural continuity (with the selected chain’s Cα residue count between 50 and 125 percent of the input-sequence length), of which 117 allowed comparison at sequence separations of at least 12 positions and 107 at separations of at least 24 positions. Of the latter 107 datasets, 35 also carried a gate score. The allosteric panel was folded separately.

### 4.4 The contact-gated Jacobian

We call the integrated method the contact-gated Jacobian. It up-weights the ESM-C categorical Jacobian coupling between any two residues that are also predicted to be in spatial contact. Writing the ESM-C coupling as J and the OF3 contact map as C, the gated coupling is J ⊙ (1 + αC), where ⊙ denotes the entrywise product and the gating strength α was fixed at 5 unless otherwise stated for gating-strength sweeps.

Because the gate multiplies the coupling rather than replacing it, it acts as a soft prior and removes no edges, and because it reuses precomputed couplings and contacts, it requires no additional training. As a hard-mask control, we also formed J ⊙ C, which sets every noncontact coupling to zero. At least half of the residue positions in the coupling matrix had to map to the predicted contact graph.

### 4.5 Sector read-out

Unless otherwise stated below, couplings were converted to sectors using the following eigendecomposition and loading-threshold rule. An average-product correction [19] was applied to the gated coupling matrix to reduce broad background coupling, and the corrected matrix was eigendecomposed. We selected the leading five eigenvectors. Each eigenvector defined a sector containing residues whose absolute loadings exceeded the mean absolute loading by more than 1.5 standard deviations. Whenever this read-out was used, the number of leading eigenvectors and the loading threshold were fixed at these values for every protein.

SCA [4] used its published significance criterion to select the eigenvectors to retain, rather than fixing their number at five. These eigenvectors were then rotated using ICA. If the rotation did not converge, the selected eigenvectors were used without rotation. The contact-gated Jacobian and the other alternative couplings used no ICA. Their sectors were read directly from eigenvector loadings.

The ungated and contact-gated Jacobian used the same diagonal convention during average-product correction. Self-couplings were set to zero before calculating the correction’s row, column, and overall means. The corrected diagonal was then set to zero before eigendecomposition.

### 4.6 Comparator methods and controls

We constructed alternative couplings from OF3 representations and predicted contacts, sequence conservation, alignment-derived coevolution, ProteinMPNN and ESM-C attention. The OF3 pair-representation comparator was obtained from its L by L by 128 PairFormer representation by taking the Frobenius norm across channels, symmetrizing the resulting matrix, and setting its diagonal to zero. No average-product correction was applied. We also extracted sectors directly from the OF3 predicted-contact graph using either its leading adjacency eigenvectors or the smallest nontrivial eigenvectors of its normalized graph Laplacian. These three OF3-derived constructions used the loading threshold described above. The sequence-conservation coupling was constructed as the outer product of per-position Kullback-Leibler conservation scores. The mutual-information coupling was computed from the alignment, and average-product correction was applied once, to the gated matrix in the common read-out. The mean-field direct-coupling analysis (Potts) coupling [15] was computed with 21 states, a Frobenius-norm read-out and a zero-sum gauge. The ProteinMPNN coupling [16] was computed as mutual information over a synthetic alignment of 256 sequences designed onto the predicted backbone, with the correction applied once in the common read-out. The sequences were generated at sampling temperature 0.1 using the vanilla v_48_020 ProteinMPNN weights. The ESM-C attention map [17] was averaged over heads and all 36 layers, then symmetrized. In the coupling-replacement comparisons, the OF3 contact gate and sector read-out were held fixed.

SCA [1, 2, 4] was computed with Robinson-Robinson background frequencies [28], sequence reweighting, and an identity filter, as an alignment-based reference. At the default settings, sequences sharing less than 20 percent identity with the reference were excluded, and sequences sharing at least 80 percent identity were down-weighted to reduce redundancy. The same SCA coevolution matrix was also passed through the gate and the common read-out to ask whether contact gating improves an alignment-based coupling. To probe the geometry, we replaced the OF3 contacts with single-sequence ESMFold2 contacts. We tested a hard-mask control and a shuffled-contact negative control. The shuffled maps preserved the number and symmetry of contacts while randomizing their positions. Figures 1b, 2c and S2 show results from one seeded shuffled-contact realization. A sensitivity analysis repeated this control with 100 independent seeds per assay dataset. Each axis used the assay datasets scorable in the real arm and all 100 shuffled realizations, giving n = 70 for curated sites, 150 for DMS and 127 for structure. The one-sided empirical P was (1 + k) / 101, where k is the number of shuffled mean paired gains at least as large as the real gain.

We also tested two alternatives to eigenvector-based sector extraction. Louvain community detection [20] was applied to the average-product-corrected ESM-C coupling graph at resolution 1.0. Communities containing fewer than four residues or more than 60 percent of the protein’s length were excluded. The remaining communities were ranked by the mean absolute coupling strength between their member residues, and up to eight highest-ranking communities were retained. For the sparse-autoencoder comparator, motivated by the approach of InterPLM [21], which used ESM-2, we trained a top-k sparse autoencoder on ESM-C layer-24 representations of 47,399 residues from 203 benchmark proteins, with 9,216 features and 32 active features per residue. Its training set overlapped the evaluated proteins, so it served as an unsupervised comparator rather than an independently trained model. Up to eight features were selected by total activation, and the residues activating each feature defined its sector. In an earlier exploratory analysis, three other selection rules were tested: features firing on 3 to 18 residues ranked by total activation, with their firing residues as the sector, and features ranked by peak activation or by peak-to-total activation, each defining a ten-residue sector. They reached curated z-scores of 1.24, 1.46 and 0.31 on the 70 assay datasets, all below the Jacobian, although the peak-activation rule had a higher pooled enrichment ratio than the Jacobian, 2.39 against 1.88.

### 4.7 Benchmark proteins and additional panels

We selected the gating strength using 70 ProteinGym [29] assay datasets from 54 distinct UniProt accessions. All included proteins carried at least one UniProt functional-site annotation. This hyperparameter-selection set was also used to evaluate curated functional-site enrichment. The structural, coevolution and DMS axes used broader coverage sets, with sample sizes reported alongside the results. The datasets spanned six functional classes, with 26 for enzymes, 14 for kinase and signaling proteins, 11 for viral proteins, 8 for transporters and channels, 6 for chaperone and proteostasis factors, 4 for transcription and DNA-binding proteins, and 1 unclassified. Table S1 lists every assay dataset and additional-panel entry with its accession and class.

The primary paired tests treated each assay dataset as a separate unit, including datasets sharing a UniProt accession. As a sensitivity analysis of the main curated functional-site comparison, we averaged assay-level scores within each accession and repeated the paired tests across the 54 accessions. The gated method retained a significant advantage over the ungated Jacobian at paired P = 1.71 × 10^−4^ and over contacts-only sectors at paired P = 5.47 × 10^−6^.

For the hyperparameter-selection set, we selected residue positions from each protein’s ProteinGym alignment by removing columns with more than 30 percent gaps. This filter retained a median of 78 percent of the sequence and could leave a non-contiguous set of canonical positions. The couplings, predicted contacts and sectors were all defined on this same position set. This alignment-based filtering was separate from any alignment retrieved internally by a structure predictor.

Two additional panels were assembled with all parameters held fixed, one to test generalization and one to test enrichment at orthosteric sites. The first was a held-out panel of 24 proteins spanning enzymes, kinases, transcription factors, chaperones, transporters and viral proteins. It was selected to have no UniProt accession overlap with the hyperparameter-selection set or the ten-chain allostery panel described below. Because selection was by accession, we measured sequence overlap with the selection set post hoc. Each held-out sequence was aligned locally against every selection-set sequence (Smith-Waterman, BLOSUM62, gap opening −11, extension −1), with identity defined as identical positions over aligned columns including gaps and coverage as aligned residues over the held-out sequence length. A held-out protein was counted as a close relative when its best hit reached at least 35 percent identity over at least 80 percent coverage. Six proteins met this criterion, and the paired comparison was repeated without them.

The second was a nine-chain orthosteric-site panel drawn from a separately assembled, hand-curated ten-chain allostery panel of classical model systems. It included the nine protein chains carrying active-site annotations. One of these nine chains, human glucokinase, was represented by two assay datasets in the hyperparameter-selection set. The other eight chains had no UniProt accession overlap with that set. All nine chains were scored on orthosteric-site residues, defined as active-site residues and residues that contact a substrate, cofactor, or primary ligand in the same pocket.

Both additional panels were prepared without the alignment-column filter, using every position in the sequence supplied to the models. For each panel, the ESM-C Jacobian and OF3 contacts were computed afresh and the gate was applied with α fixed at 5.

### 4.8 Functional-site and mechanism annotations

We queried UniProt [18] for active-site, binding-site, general-site, DNA-binding, metal-binding and calcium-binding features. The retrieved annotations contained no metal- or calcium-binding features. Annotations were not filtered by evidence code, so they include sites inferred by similarity as well as experimentally supported ones. Motif, region, transmembrane and intramembrane features were excluded. Protein-protein interface residues were obtained from the PDBe graph API [30] in UniProt numbering. Phosphorylation sites were obtained from the UniProt modified-residue features whose description denotes phosphorylation. All annotations were mapped onto each protein’s canonical sequence before scoring.

### 4.9 Pairwise epistasis

Pairwise epistasis was analyzed at the residue-pair level. For each measured double mutant, epistasis was its DMS score minus the sum of the corresponding single-mutant scores. Each residue pair was assigned the median absolute epistasis across its measured double-mutant variants. Eligible pairs were separated by at least six sequence positions and were not in contact in the OF3 predicted structure.

Pairs sharing a sector were compared with pairs that did not share a sector by coarsened exact matching. Strata were defined by protein, a sequence-separation bin, a burial tertile and a single-mutant-sensitivity tertile. The minimum predicted-structure Cα contact degree of the two residues was used as the burial proxy. The effect was a stratified Cliff’s delta pooled over strata containing at least one pair from each group. Confidence intervals were obtained by resampling matched strata, and P values by permuting co-sector labels within each stratum. A size-preserving shuffle of the sector labels served as a further control.

For same-chain SKEMPI v2 [31] double-mutant cycles, the interaction energy was the double-mutant binding free-energy change relative to wild type minus the two corresponding single-mutant changes. We used Spearman correlation to compare absolute interaction energies with coupling magnitudes.

We assessed whether the folding-stability dataset of Tsuboyama et al. [23] contained enough distinct residue pairs for the same test. For each domain, we counted pairs separated by at least six sequence positions for which the double mutant, both corresponding single mutants and the wild type had usable folding free-energy estimates and confidence intervals. This count is an upper bound on eligible co-sector pairs because applying sector membership and excluding direct contacts can only reduce it.

### 4.10 Evaluation axes

We evaluated sector quality on four axes using the same scoring rule for every method. A separate score was calculated for the protein represented by each ProteinGym assay dataset or for each additional-panel protein or chain. Curated functional-site enrichment was scored on the union of each protein’s sectors. DMS enrichment, structural continuity and long-range coevolution were scored per sector and averaged across scorable sectors within each protein.

Curated functional-site enrichment measures the overlap between the sector union and annotated functional positions. The observed overlap was converted to a size-controlled z-score against 2,000 random residue sets of the same size drawn from the same protein. We reported the mean enrichment z across these evaluation units. Orthosteric- and allosteric-site enrichment in the allostery panel used 5,000 random sets.

DMS function measures whether sector residues are enriched among mutation-sensitive positions in DMS data. For each residue, sensitivity was the mean absolute DMS score across measured single-amino-acid substitutions. Positions exceeding the within-assay mean sensitivity by more than one standard deviation were classified as sensitive. Because this definition treats a score of zero as wild-type-like, which was not verified for each assay, we repeated the comparison with three definitions that do not rely on it, each assuming that higher scores indicate higher fitness. These were minus the mean score at a position, minus the median score at a position, and the fraction of a position’s substitutions that fell in the lowest quartile of all single-mutant scores in the assay. The sensitive-position threshold, the sectors and the odds-ratio calculation were unchanged. For every scorable sector in every method, we added 0.5 to each cell of the two-by-two contingency table before calculating the odds ratio. These odds ratios were averaged across scorable sectors within each protein.

Structural continuity (density_z) measures the spatial compactness of a sector as the z-score of its Cα contact density. It uses the same 8 Å contact definition and short-range exclusion as the gate, scored against a null of 1,000 random residue sets of matched size and averaged across the sectors that could be scored. Density was measured on an experimentally determined structure that was not used to construct the gate. Residues were mapped to the experimental structure by global sequence alignment.

Long-range coevolution (coev_z_long) measures the mean average-product-corrected mutual information among sector residues for pairs separated by more than 12 positions in sequence. It was scored as a z-score against 500 random residue sets of matched size and averaged across scorable sectors within each protein. This axis uses the alignment and does not require an experimental structure. A sector required at least two residues mapped to the alignment, a residue pair separated by more than 12 positions and a defined matched-null z-score. Only scorable sectors contributed to each protein’s mean. Each coevolution comparison used a fixed common set of assay datasets with defined long-range z-scores for every included method, giving 196 assay datasets for the four-method comparison and 194 for the three-method comparison. Undefined scores were not imputed. Dataset coverage differed across axes and is reported with each result.

### 4.11 Category breakouts and contiguity

The same sector union and size-controlled null were applied separately to the small-molecule-binding and catalytic breakouts from the curated annotations, to protein-protein interface residues from PDBe, and to phosphosites from UniProt.

We measured contiguity on an ESMFold2 contact graph that was not used in the OF3 gate. For each sector, we calculated the fraction of residues in its largest connected component and averaged these fractions within each protein. We converted that average to a z-score using 500 null realizations, each containing random residue sets matched to the observed sector sizes. Across sectors and assay datasets, we divided the total number of functional residues within the largest components by the total number of functional residues within the sectors. The same quantities were also computed on experimental contact graphs built from deposited structures. Comparisons used the same 210 assay datasets for all three methods on ESMFold2 graphs and the same 160 assay datasets on experimental graphs. The experimental-graph connectivity analysis used a separate inclusion rule, requiring at least 30 percent of each method’s indexed positions to map to the deposited structure. It included 160 assay datasets, compared with 128 selected by the structure-quality filter for the structural-continuity analysis.

We evaluated allosteric conduits on OF3 and ESMFold2 contact graphs for chains carrying both allosteric and active-site annotations. A chain was scored as bridged when at least one sector contained a connected component linking distinct allosteric and active-site residues. For each method and graph, we estimated chain-specific bridging probabilities from 2,000 randomizations matched to the sector sizes and tested the observed number of bridged chains using a one-sided Poisson-binomial test.

### 4.12 Statistical analysis

Unless otherwise stated, primary method comparisons were paired within assay datasets or additional-panel proteins and tested using two-sided Wilcoxon signed-rank tests against the ungated ESM-C Jacobian. We calculated 95 percent percentile-bootstrap confidence intervals for per-method means and mean paired differences using 10,000 resamples of those evaluation units. Random-number seeds were fixed. Bootstrap resampling used base seed 0, with a separate stream derived for each comparison. Random residue sets for the curated-site, connectivity and conduit nulls used base seed 0, and those for long-range coevolution used base seed 42, each drawn from a stream derived by hashing the assay dataset, the method and, where applicable, the sector. Structural-continuity nulls used seed 42 plus the sector index. The single shuffled-contact realization was drawn from one stream seeded at 0, and the 100 sensitivity realizations used seeds derived by hashing the assay dataset and replicate number. The intervals underlying Table 1 are reported in Table S3. Sample sizes are reported with each result. P values were not adjusted for multiple comparisons. Sensitivity-grid and category-specific comparisons are interpreted as exploratory.

### 4.13 Data and code availability

DMS assays were obtained from ProteinGym v1.3 [29] (https://proteingym.org). Functional-site and post-translational-modification annotations were obtained from UniProt [18] through its REST API in May and June 2026 (https://rest.uniprot.org). Double-mutant binding free energies were obtained from SKEMPI v2 [31] (https://life.bsc.es/pid/skempi2), and protein-protein interface residues from the PDBe graph API [30] (https://www.ebi.ac.uk/pdbe). Mega-scale folding stability measurements used in the epistasis census were obtained from Tsuboyama et al. [23] (Zenodo 10.5281/zenodo.7992926).

Structure prediction used OpenFold3 0.3.1 [14, 27] (checkpoint of3_ft3_v1.pt, Zenodo 10.5281/zenodo.17485510) and ESMFold2 [22] (Chan Zuckerberg Biohub). Language-model couplings were computed using ESM-C esmc_600m [13, 22] via the EvolutionaryScale esm package version 3.2.3 [24, 25], and sequence-design couplings used ProteinMPNN weights v_48_020 [16]. The reported method comparisons were analyzed using Python 3.12.12 with NumPy 2.4.1 [32], SciPy 1.17.0 [33], and scikit-learn 1.8.0 [34].

The predicted structures, sector assignments, and pre-aggregated summary tables that support the case studies and figures are deposited at Zenodo (https://doi.org/10.5281/zenodo.24730161). All code needed to reproduce the couplings, gates, sector read-out, and evaluation axes is available on GitHub (https://github.com/mayingxiang/contact-gated-jacobian).

## References

1. Steve W. Lockless, Rama Ranganathan. Evolutionarily conserved pathways of energetic connectivity in protein families. Science 286, 295–299. 1999. doi:10.1126/science.286.5438.295.

2. Najeeb Halabi, Olivier Rivoire, Stanislas Leibler, Rama Ranganathan. Protein sectors: evolutionary units of three-dimensional structure. Cell 138, 774–786. 2009. doi:10.1016/j.cell.2009.07.038.

3. Richard N. McLaughlin Jr, Frank J. Poelwijk, Arjun Raman, Walraj S. Gosal, Rama Ranganathan. The spatial architecture of protein function and adaptation. Nature 491, 138–142. 2012. doi:10.1038/nature11500.

4. Olivier Rivoire, Kimberly A. Reynolds, Rama Ranganathan. Evolution-based functional decomposition of proteins. PLoS Computational Biology 12, e1004817. 2016. doi:10.1371/journal.pcbi.1004817.

5. Tiberiu Teşileanu, Lucy J. Colwell, Stanislas Leibler. Protein Sectors: Statistical Coupling Analysis versus Conservation. PLoS Computational Biology 11(2), e1004091. 2015. doi:10.1371/journal.pcbi.1004091.

6. Alexander Rives, Joshua Meier, Tom Sercu, Siddharth Goyal, Zeming Lin, Jason Liu, et al. Biological structure and function emerge from scaling unsupervised learning to 250 million protein sequences. Proceedings of the National Academy of Sciences 118(15), e2016239118. 2021. doi:10.1073/pnas.2016239118.

7. Zhidian Zhang, Hannah K. Wayment-Steele, Garyk Brixi, Haobo Wang, Dorothee Kern, Sergey Ovchinnikov. Protein language models learn evolutionary statistics of interacting sequence motifs. Proceedings of the National Academy of Sciences 121, e2406285121. 2024. doi:10.1073/pnas.2406285121.

8. Zeming Lin, Halil Akin, Roshan Rao, Brian Hie, Zhongkai Zhu, Wenting Lu, et al. Evolutionary-scale prediction of atomic-level protein structure with a language model. Science 379, 1123–1130. 2023. doi:10.1126/science.ade2574.

9. John Jumper, Richard Evans, Alexander Pritzel, Tim Green, Michael Figurnov, Olaf Ronneberger, et al. Highly accurate protein structure prediction with AlphaFold. Nature 596(7873), 583–589. 2021. doi:10.1038/s41586-021-03819-2.

10. A. D. Wilkins, R. Lua, S. Erdin, R. M. Ward, O. Lichtarge. Sequence and structure continuity of evolutionary importance improves protein functional site discovery and annotation. Protein Science 19(7), 1296–1311. 2010. doi:10.1002/pro.406.

11. Anna R. Panchenko, Fyodor Kondrashov, Stephen Bryant. Prediction of functional sites by analysis of sequence and structure conservation. Protein Science 13(4), 884–892. 2004. doi:10.1110/ps.03465504.

12. John A. Capra, Roman A. Laskowski, Janet M. Thornton, Mona Singh, Thomas A. Funkhouser. Predicting protein ligand binding sites by combining evolutionary sequence conservation and 3D structure. PLoS Computational Biology 5(12), e1000585. 2009. doi:10.1371/journal.pcbi.1000585.

13. ESM Team. ESM Cambrian: Revealing the mysteries of proteins with unsupervised learning. https://www.evolutionaryscale.ai/blog/esm-cambrian 2024. Checkpoint esmc_600m.

14. The OpenFold3 Team. OpenFold3-preview. Zenodo 2025. doi:10.5281/zenodo.17485510. Version 0.3.1-zenodo, checkpoint of3_ft3_v1.pt

15. Faruck Morcos, Andrea Pagnani, Bryan Lunt, Arianna Bertolino, Debora S. Marks, Chris Sander, et al. Direct-coupling analysis of residue coevolution captures native contacts across many protein families. Proceedings of the National Academy of Sciences 108, E1293–E1301. 2011. doi:10.1073/pnas.1111471108.

16. J. Dauparas, I. Anishchenko, N. Bennett, H. Bai, R. J. Ragotte, L. F. Milles, et al. Robust deep learning-based protein sequence design using ProteinMPNN. Science 378, 49–56. 2022. doi:10.1126/science.add2187.

17. Roshan Rao, Joshua Meier, Tom Sercu, Sergey Ovchinnikov, Alexander Rives. Transformer protein language models are unsupervised structure learners. International Conference on Learning Representations. 2021. Preprint: doi:10.1101/2020.12.15.422761.

18. The UniProt Consortium. UniProt: the Universal Protein Knowledgebase in 2025. Nucleic Acids Research 53, D609–D617. 2025. doi:10.1093/nar/gkae1010.

19. Stanley D. Dunn, Lindi M. Wahl, Gregory B. Gloor. Mutual information without the influence of phylogeny or entropy dramatically improves residue contact prediction. Bioinformatics 24, 333–340. 2008. doi:10.1093/bioinformatics/btm604.

20. Vincent D. Blondel, Jean-Loup Guillaume, Renaud Lambiotte, Etienne Lefebvre. Fast unfolding of communities in large networks. Journal of Statistical Mechanics: Theory and Experiment 2008, P10008. 2008. doi:10.1088/1742-5468/2008/10/P10008.

21. Elana Simon, James Zou. InterPLM: discovering interpretable features in protein language models via sparse autoencoders. Nature Methods 22, 2107–2117. 2025. doi:10.1038/s41592-025-02836-7.

22. Salvatore Candido, Thomas Hayes, Alexander Derry, Roshan Rao, Zeming Lin, Robert Verkuil, et al. Language Modeling Materializes a World Model of Protein Biology. bioRxiv 2026. doi:10.64898/2026.06.03.729735. Describes ESM-C and introduces ESMFold2. Weights biohub/ESMFold2, esm version 3.3.0

23. Kotaro Tsuboyama, Justas Dauparas, Jonathan Chen, Elodie Laine, Yasser Mohseni Behbahani, Jonathan J. Weinstein, et al. Mega-scale experimental analysis of protein folding stability in biology and design. Nature 620, 434–444. 2023. doi:10.1038/s41586-023-06328-6.

24. Zeming Lin, Chetan Mishra, santiag0m, Jun Gong, Neil Thomas, Ishaan Mathur, et al. evolutionaryscale/esm: v3.2.3. Zenodo 2025. doi:10.5281/zenodo.17353381.

25. Thomas Hayes, Roshan Rao, Halil Akin, Nicholas J. Sofroniew, Deniz Oktay, Zeming Lin, et al. Simulating 500 million years of evolution with a language model. Science 387, 850–858. 2025. doi:10.1126/science.ads0018.

26. Gustaf Ahdritz, Nazim Bouatta, Christina Floristean, Sachin Kadyan, Qinghui Xia, William Gerecke, et al. OpenFold: retraining AlphaFold2 yields new insights into its learning mechanisms and capacity for generalization. Nature Methods 21, 1514–1524. 2024. doi:10.1038/s41592-024-02272-z.

27. Josh Abramson, Jonas Adler, Jack Dunger, Richard Evans, Tim Green, Alexander Pritzel, et al. Accurate structure prediction of biomolecular interactions with AlphaFold 3. Nature 630, 493–500. 2024. doi:10.1038/s41586-024-07487-w.

28. Arthur B. Robinson, Laurelee R. Robinson. Distribution of glutamine and asparagine residues and their near neighbors in peptides and proteins. Proceedings of the National Academy of Sciences 88, 8880–8884. 1991. doi:10.1073/pnas.88.20.8880.

29. Pascal Notin, Aaron W. Kollasch, Daniel Ritter, Lood van Niekerk, Steffanie Paul, Han Spinner, et al. ProteinGym: Large-Scale Benchmarks for Protein Fitness Prediction and Design. Advances in Neural Information Processing Systems 36, Datasets and Benchmarks Track, 64331-64379. 2023. doi:10.52202/075280-2810.

30. PDBe-KB consortium. PDBe-KB: a community-driven resource for structural and functional annotations. Nucleic Acids Research 48, D344–D353. 2020. doi:10.1093/nar/gkz853.

31. Justina Jankauskaitė, Brian Jiménez-García, Justas Dapkūnas, Juan Fernández-Recio, Iain H. Moal. SKEMPI 2.0: an updated benchmark of changes in protein-protein binding energy, kinetics and thermodynamics upon mutation. Bioinformatics 35, 462–469. 2019. doi:10.1093/bioinformatics/bty635.

32. Charles R. Harris, K. Jarrod Millman, Stéfan J. van der Walt, et al. Array programming with NumPy. Nature 585, 357–362. 2020. doi:10.1038/s41586-020-2649-2.

33. Pauli Virtanen, Ralf Gommers, Travis E. Oliphant, et al. SciPy 1.0: fundamental algorithms for scientific computing in Python. Nature Methods 17, 261–272. 2020. doi:10.1038/s41592-019-0686-2.

34. Fabian Pedregosa, Gaël Varoquaux, Alexandre Gramfort, Vincent Michel, Bertrand Thirion, Olivier Grisel, et al. Scikit-learn: Machine learning in Python. Journal of Machine Learning Research 12, 2825–2830. 2011.

