## Supplemental information for "Contact-gated Jacobians identify functionally coupled residues in proteins"

### Supplementary information

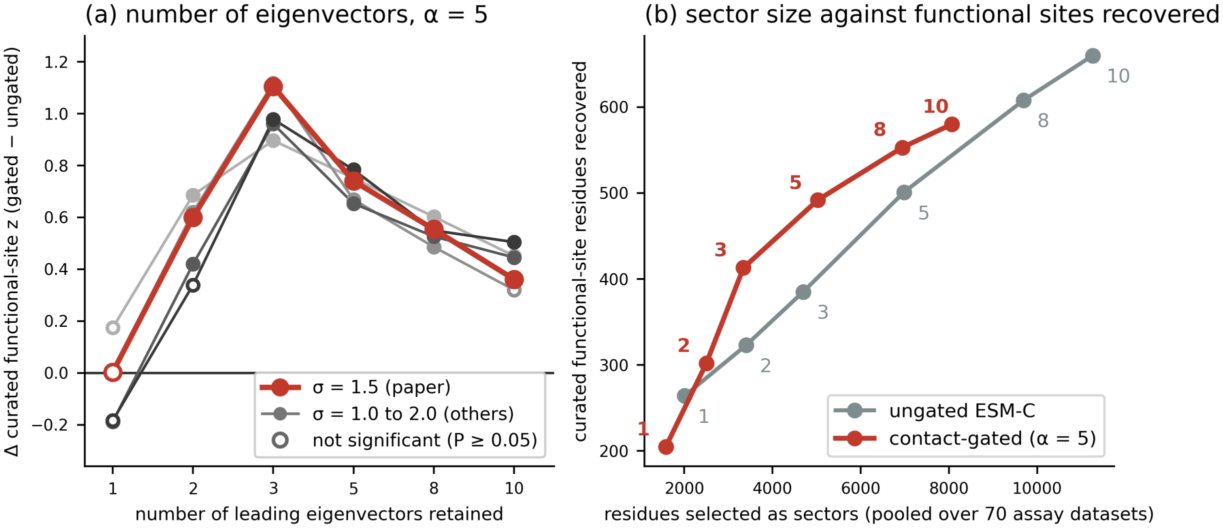


**Figure S1.** Sensitivity to sector read-out with $\alpha$ fixed at 5. (a) The paired change in curated functional-site enrichment between gated and ungated sectors across eigenvector counts and loading thresholds. Filled markers indicate paired Wilcoxon P below 0.05 and open markers indicate nonsignificant comparisons, using the same 70 assay datasets. (b) The numbers of selected residues and recovered curated functional-site residues pooled over those datasets at a loading threshold of 1.5 standard deviations. Point labels give the number of retained eigenvectors.

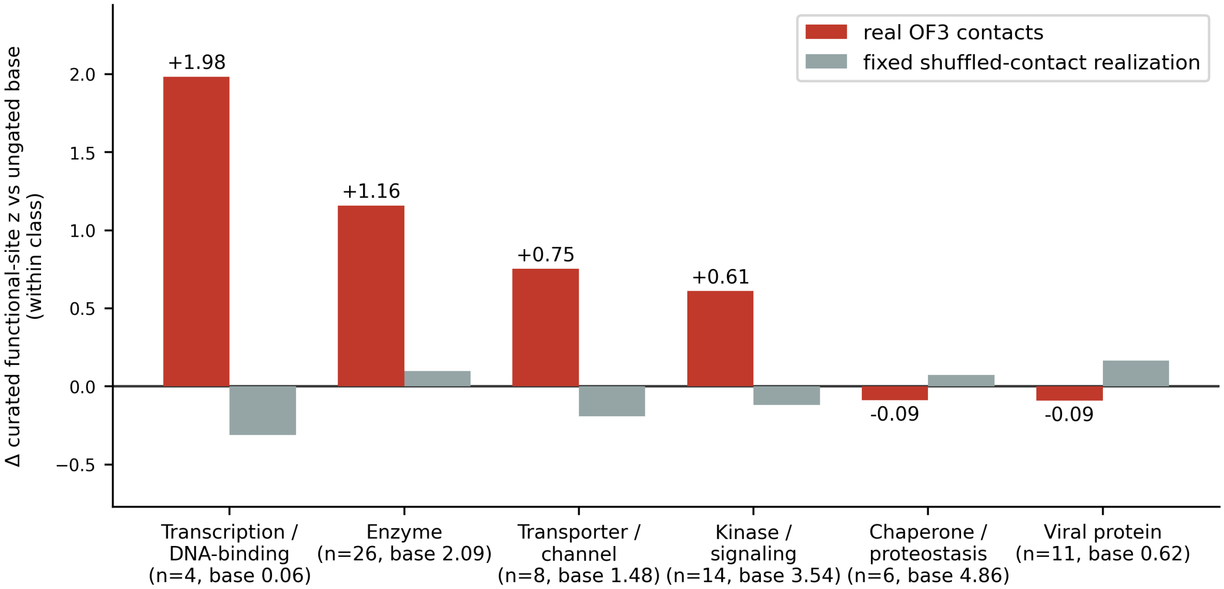


**Figure S2.** The contact-gating gain across biological classes, compared with one seeded shuffled-contact realization. Bars show the change in curated functional-site enrichment z relative to the ungated ESM-C baseline for the OF3 contact gate at $\alpha = 5$ and for the shuffled control matched for contact number and symmetry. Classes are ordered by the mean gain with the real gate and labeled with their numbers of assay datasets and ungated baselines. One unclassified assay dataset is not shown. Among the six displayed classes, the largest mean gain occurred in the smallest class, which contained four assay datasets. Shuffled mean gains in these classes ranged from −0.31 to +0.17.

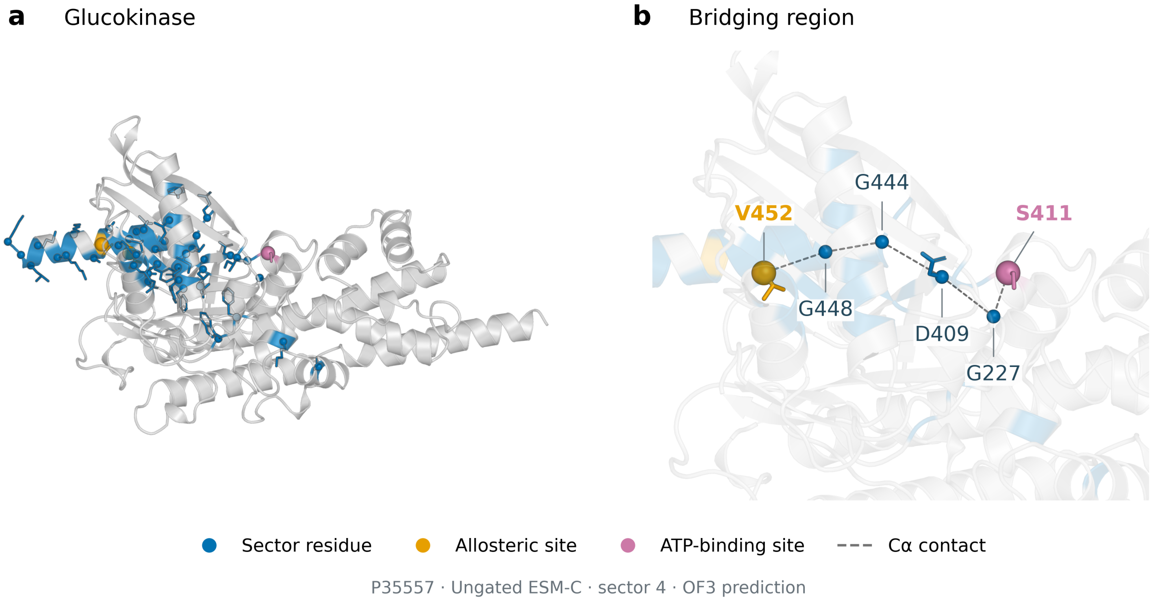


**Figure S3.** An ungated ESM-C sector connecting annotated allosteric and ATP-binding residues in human glucokinase. (a) OF3 prediction of glucokinase (P35557), with the 43 residues of sector 4 highlighted in blue. Annotated allosteric residues V452 and V455 are gold, and the annotated ATP-binding residue S411 is magenta. (b) A close-up in the same orientation shows the shortest sector-internal contact path from V452 to S411. Spheres mark Cα atoms. Dashed gray segments mark scored contacts with Cα distances at most 8 Å and sequence separations of at least four positions. Solid sticks show atomic bonds. This illustrates the geometric bridging criterion used in Table S2.

**Table S1.** Assay datasets and proteins included in the study panels. The hyperparameter-selection set contains 70 ProteinGym assay datasets from 54 UniProt accessions, each carrying at least one UniProt functional-site annotation. The two additional panels were assembled separately and scored with all parameters fixed. The allostery panel contains ten chains, of which the nine carrying active-site annotations were scored for orthosteric enrichment. Length is the number of residues in the reference sequence for each assay dataset of the hyperparameter-selection set, and in the sequence supplied to the models for the two additional panels, which for some entries is a folded window or a single domain rather than the full chain. For the hyperparameter-selection set, analyses used only the positions retained by the alignment-column filter, a median of 78 percent of this length. Three accessions (A0A192B1T2, A0A2Z5U3Z0 and A4D664, covering four assay datasets) have since been withdrawn from UniProt, and their site annotation was taken from the copy retrieved when the panel was built. The organism of A0A192B1T2 is HIV-1, inferred from the ProteinGym dataset name. The identifier ood_polio3c was assigned during panel construction and is kept for traceability. The protein is the foot-and-mouth disease virus 3C protease. Classes for the allostery panel were assigned separately and need not match the six benchmark classes.

| Panel | Identifier | UniProt | Class | Organism | Length | Dataset or name |
|---|---|---|---|---|---|---|
| Hyperparameter-selection set | a0a192b1t2_9hiv1_haddox_2018 | A0A192B1T2 | viral | HIV-1 (inferred) | 852 | A0A192B1T2_9HIV1_Haddox_2018 |
| Hyperparameter-selection set | a0a2z5u3z0_9infa_doud_2016 | A0A2Z5U3Z0 | viral | Influenza A virus | 565 | A0A2Z5U3Z0_9INFA_Doud_2016 |
| Hyperparameter-selection set | a0a2z5u3z0_9infa_wu_2014 | A0A2Z5U3Z0 | viral | Influenza A virus | 565 | A0A2Z5U3Z0_9INFA_Wu_2014 |
| Hyperparameter-selection set | a4_human_seuma_2022 | P05067 | kinase and signaling | Homo sapiens | 770 | A4_HUMAN_Seuma_2022 |
| Hyperparameter-selection set | a4d664_9infa_soh_2019 | A4D664 | viral | Influenza A virus | 759 | A4D664_9INFA_Soh_2019 |
| Hyperparameter-selection set | ace2_human_chan_2020 | Q9BYF1 | enzyme | Homo sapiens | 805 | ACE2_HUMAN_Chan_2020 |
| Hyperparameter-selection set | adrb2_human_jones_2020 | P07550 | kinase and signaling | Homo sapiens | 413 | ADRB2_HUMAN_Jones_2020 |
| Hyperparameter-selection set | aicda_human_gajula_2014_3cycles | Q9GZX7 | transcription and DNA-binding | Homo sapiens | 198 | AICDA_HUMAN_Gajula_2014_3cycles |
| Hyperparameter-selection set | amie_pseae_wrenbeck_2017 | P11436 | enzyme | Pseudomonas aeruginosa | 346 | AMIE_PSEAE_Wrenbeck_2017 |
| Hyperparameter-selection set | blat_ecolx_deng_2012 | P62593 | enzyme | Escherichia coli | 286 | BLAT_ECOLX_Deng_2012 |
| Hyperparameter-selection set | blat_ecolx_firnberg_2014 | P62593 | enzyme | Escherichia coli | 286 | BLAT_ECOLX_Firnberg_2014 |
| Hyperparameter-selection set | blat_ecolx_jacquier_2013 | P62593 | enzyme | Escherichia coli | 286 | BLAT_ECOLX_Jacquier_2013 |
| Hyperparameter-selection set | blat_ecolx_stiffler_2015 | P62593 | enzyme | Escherichia coli | 286 | BLAT_ECOLX_Stiffler_2015 |
| Hyperparameter-selection set | calm1_human_weile_2017 | P0DP23 | kinase and signaling | Homo sapiens | 149 | CALM1_HUMAN_Weile_2017 |
| Hyperparameter-selection set | cas9_strp1_spencer_2017_positive | Q99ZW2 | enzyme | Streptococcus pyogenes serotype M1 | 1368 | CAS9_STRP1_Spencer_2017_positive |
| Hyperparameter-selection set | catr_chlre_tsuboyama_2023_2ami | P05434 | unclassified | Chlamydomonas reinhardtii | 72 | CATR_CHLRE_Tsuboyama_2023_2AMI |
| Hyperparameter-selection set | cbs_human_sun_2020 | P35520 | enzyme | Homo sapiens | 551 | CBS_HUMAN_Sun_2020 |
| Hyperparameter-selection set | cp2c9_human_amorosi_2021_abundance | P11712 | enzyme | Homo sapiens | 490 | CP2C9_HUMAN_Amorosi_2021_abundance |
| Hyperparameter-selection set | cp2c9_human_amorosi_2021_activity | P11712 | enzyme | Homo sapiens | 490 | CP2C9_HUMAN_Amorosi_2021_activity |
| Hyperparameter-selection set | erbb2_human_elazar_2016 | P04626 | kinase and signaling | Homo sapiens | 1255 | ERBB2_HUMAN_Elazar_2016 |
| Hyperparameter-selection set | esta_bacsu_nutschel_2020 | P37957 | enzyme | Bacillus subtilis | 212 | ESTA_BACSU_Nutschel_2020 |
| Hyperparameter-selection set | gal4_yeast_kitzman_2015 | P04386 | transcription and DNA-binding | Saccharomyces cerevisiae | 881 | GAL4_YEAST_Kitzman_2015 |
| Hyperparameter-selection set | his7_yeast_pokusaeva_2019 | P06633 | enzyme | Saccharomyces cerevisiae | 220 | HIS7_YEAST_Pokusaeva_2019 |
| Hyperparameter-selection set | hmdh_human_jiang_2019 | P04035 | enzyme | Homo sapiens | 888 | HMDH_HUMAN_Jiang_2019 |
| Hyperparameter-selection set | hsp82_yeast_cote_hammarlof_2020_growth_h2o2 | P02829 | chaperone and proteostasis | Saccharomyces cerevisiae | 709 | HSP82_YEAST_Cote-Hammarlof_2020_growth-H2O2 |
| Hyperparameter-selection set | hsp82_yeast_flynn_2019 | P02829 | chaperone and proteostasis | Saccharomyces cerevisiae | 709 | HSP82_YEAST_Flynn_2019 |
| Hyperparameter-selection set | hsp82_yeast_mishra_2016 | P02829 | chaperone and proteostasis | Saccharomyces cerevisiae | 709 | HSP82_YEAST_Mishra_2016 |
| Hyperparameter-selection set | hxk4_human_gersing_2022_activity | P35557 | enzyme | Homo sapiens | 465 | HXK4_HUMAN_Gersing_2022_activity |
| Hyperparameter-selection set | hxk4_human_gersing_2023_abundance | P35557 | enzyme | Homo sapiens | 465 | HXK4_HUMAN_Gersing_2023_abundance |
| Hyperparameter-selection set | kcnj2_mouse_coyote_maestas_2022_function | P35561 | transporter and channel | Mus musculus | 428 | KCNJ2_MOUSE_Coyote-Maestas_2022_function |
| Hyperparameter-selection set | kcnj2_mouse_coyote_maestas_2022_surface | P35561 | transporter and channel | Mus musculus | 428 | KCNJ2_MOUSE_Coyote-Maestas_2022_surface |

| Panel | Identifier | UniProt | Class | Organism | Length | Dataset or name |
|---|---|---|---|---|---|---|
| Hyperparameter-selection set | kka2_klepn_melnikov_2014 | P00552 | enzyme | Klebsiella pneumoniae | 264 | KKA2_KLEPN_Melnikov_2014 |
| Hyperparameter-selection set | lyam1_human_elazar_2016 | P14151 | transporter and channel | Homo sapiens | 372 | LYAM1_HUMAN_Elazar_2016 |
| Hyperparameter-selection set | met_human_estevam_2023 | P08581 | kinase and signaling | Homo sapiens | 287 | MET_HUMAN_Estevam_2023 |
| Hyperparameter-selection set | mk01_human_brenan_2016 | P28482 | kinase and signaling | Homo sapiens | 360 | MK01_HUMAN_Brenan_2016 |
| Hyperparameter-selection set | msh2_human_jia_2020 | P43246 | kinase and signaling | Homo sapiens | 934 | MSH2_HUMAN_Jia_2020 |
| Hyperparameter-selection set | mthr_human_weile_2021 | P42898 | enzyme | Homo sapiens | 656 | MTHR_HUMAN_Weile_2021 |
| Hyperparameter-selection set | npc1_human_erwood_2022_hek293t | O15118 | transporter and channel | Homo sapiens | 1278 | NPC1_HUMAN_Erwood_2022_HEK293T |
| Hyperparameter-selection set | npc1_human_erwood_2022_rpe1 | O15118 | transporter and channel | Homo sapiens | 1278 | NPC1_HUMAN_Erwood_2022_RPE1 |
| Hyperparameter-selection set | nram_i33a0_jiang_2016 | P03470 | enzyme | Influenza A virus | 453 | NRAM_I33A0_Jiang_2016 |
| Hyperparameter-selection set | nud15_human_suiter_2020 | Q9NV35 | enzyme | Homo sapiens | 164 | NUD15_HUMAN_Suiter_2020 |
| Hyperparameter-selection set | opsd_human_wan_2019 | P08100 | kinase and signaling | Homo sapiens | 348 | OPSD_HUMAN_Wan_2019 |
| Hyperparameter-selection set | otc_human_lo_2023 | P00480 | enzyme | Homo sapiens | 354 | OTC_HUMAN_Lo_2023 |
| Hyperparameter-selection set | oxda_rhoto_vanella_2023_activity | P80324 | enzyme | Rhodotorula toruloides | 364 | OXDA_RHOTO_Vanella_2023_activity |
| Hyperparameter-selection set | oxda_rhoto_vanella_2023_expression | P80324 | enzyme | Rhodotorula toruloides | 364 | OXDA_RHOTO_Vanella_2023_expression |
| Hyperparameter-selection set | p53_human_kotler_2018 | P04637 | transcription and DNA-binding | Homo sapiens | 393 | P53_HUMAN_Kotler_2018 |
| Hyperparameter-selection set | polg_hcvjf_qi_2014 | Q99IB8 | viral | Hepatitis C virus genotype 2a (isolate JFH-1) | 3033 | POLG_HCVJF_Qi_2014 |
| Hyperparameter-selection set | pparg_human_majithia_2016 | P37231 | kinase and signaling | Homo sapiens | 505 | PPARG_HUMAN_Majithia_2016 |
| Hyperparameter-selection set | ppm1d_human_miller_2022 | O15297 | enzyme | Homo sapiens | 605 | PPM1D_HUMAN_Miller_2022 |
| Hyperparameter-selection set | prkn_human_clausen_2023 | O60260 | chaperone and proteostasis | Homo sapiens | 465 | PRKN_HUMAN_Clausen_2023 |
| Hyperparameter-selection set | r1ab_sars2_flynn_2022 | P0DTD1 | viral | Severe acute respiratory syndrome coronavirus 2 | 306 | R1AB_SARS2_Flynn_2022 |
| Hyperparameter-selection set | raf1_human_zinkus_boltz_2019 | P04049 | kinase and signaling | Homo sapiens | 648 | RAF1_HUMAN_Zinkus-Boltz_2019 |
| Hyperparameter-selection set | rash_human_bandaru_2017 | P01112 | enzyme | Homo sapiens | 189 | RASH_HUMAN_Bandaru_2017 |
| Hyperparameter-selection set | rpc1_bp434_tsuboyama_2023_1r69 | P16117 | viral | Enterobacteria phage 434 | 61 | RPC1_BP434_Tsuboyama_2023_1R69 |
| Hyperparameter-selection set | rpc1_lambd_li_2019_high_expression | P03034 | viral | Escherichia phage lambda | 237 | RPC1_LAMBD_Li_2019_high-expression |
| Hyperparameter-selection set | rpc1_lambd_li_2019_low_expression | P03034 | viral | Escherichia phage lambda | 237 | RPC1_LAMBD_Li_2019_low-expression |
| Hyperparameter-selection set | sc6a4_human_young_2021 | P31645 | transporter and channel | Homo sapiens | 630 | SC6A4_HUMAN_Young_2021 |
| Hyperparameter-selection set | sda_bacsu_tsuboyama_2023_1pv0 | Q7WY62 | kinase and signaling | Bacillus subtilis | 44 | SDA_BACSU_Tsuboyama_2023_1PV0 |
| Hyperparameter-selection set | serc_human_xie_2023 | Q9Y617 | enzyme | Homo sapiens | 370 | SERC_HUMAN_Xie_2023 |
| Hyperparameter-selection set | sox30_human_tsuboyama_2023_7jjk | O94993 | transcription and DNA-binding | Homo sapiens | 57 | SOX30_HUMAN_Tsuboyama_2023_7JJK |
| Hyperparameter-selection set | spike_sars2_starr_2020_binding | P0DTC2 | viral | Severe acute respiratory syndrome coronavirus 2 | 1273 | SPIKE_SARS2_Starr_2020_binding |
| Hyperparameter-selection set | spike_sars2_starr_2020_expression | P0DTC2 | viral | Severe acute respiratory syndrome coronavirus 2 | 1273 | SPIKE_SARS2_Starr_2020_expression |
| Hyperparameter-selection set | src_human_ahler_2019 | P12931 | kinase and signaling | Homo sapiens | 536 | SRC_HUMAN_Ahler_2019 |

| Panel | Identifier | UniProt | Class | Organism | Length | Dataset or name |
|---|---|---|---|---|---|---|
| Hyperparameter-selection set | src_human_chakraborty_2023_binding_das_25um | P12931 | kinase and signaling | Homo sapiens | 536 | SRC_HUMAN_Chakraborty_2023_binding-DAS_25uM |
| Hyperparameter-selection set | src_human_nguyen_2022 | P12931 | kinase and signaling | Homo sapiens | 536 | SRC_HUMAN_Nguyen_2022 |
| Hyperparameter-selection set | sumo1_human_weile_2017 | P63165 | chaperone and proteostasis | Homo sapiens | 101 | SUMO1_HUMAN_Weile_2017 |
| Hyperparameter-selection set | tpmt_human_matreyek_2018 | P51580 | enzyme | Homo sapiens | 245 | TPMT_HUMAN_Matreyek_2018 |
| Hyperparameter-selection set | ubc9_human_weile_2017 | P63279 | chaperone and proteostasis | Homo sapiens | 159 | UBC9_HUMAN_Weile_2017 |
| Hyperparameter-selection set | vkor1_human_chiasson_2020_abundance | Q9BQB6 | transporter and channel | Homo sapiens | 163 | VKOR1_HUMAN_Chiasson_2020_abundance |
| Hyperparameter-selection set | vkor1_human_chiasson_2020_activity | Q9BQB6 | transporter and channel | Homo sapiens | 163 | VKOR1_HUMAN_Chiasson_2020_activity |
| Held-out panel | ood_ca2 | P00918 | enzyme | Homo sapiens | 260 | Carbonic anhydrase 2 |
| Held-out panel | ood_lyz | P00698 | enzyme | Gallus gallus | 147 | Lysozyme C (chicken) |
| Held-out panel | ood_tryp | P00760 | enzyme | Bos taurus | 246 | Cationic trypsin (bovine) |
| Held-out panel | ood_gapdh | P04406 | enzyme | Homo sapiens | 335 | GAPDH |
| Held-out panel | ood_pgk1 | P00558 | enzyme | Homo sapiens | 417 | Phosphoglycerate kinase 1 |
| Held-out panel | ood_cdk2 | P24941 | kinase and signaling | Homo sapiens | 298 | Cyclin-dependent kinase 2 |
| Held-out panel | ood_pka | P17612 | kinase and signaling | Homo sapiens | 351 | PKA catalytic subunit alpha |
| Held-out panel | ood_abl1 | P00519 | kinase and signaling | Homo sapiens | 252 | Tyrosine-protein kinase ABL1 |
| Held-out panel | ood_akt1 | P31749 | kinase and signaling | Homo sapiens | 480 | RAC-alpha S/T kinase (AKT1) |
| Held-out panel | ood_cdk1 | P06493 | kinase and signaling | Homo sapiens | 297 | Cyclin-dependent kinase 1 |
| Held-out panel | ood_glut1 | P11166 | transporter and channel | Homo sapiens | 492 | Glucose transporter 1 (SLC2A1) |
| Held-out panel | ood_aqp1 | P29972 | transporter and channel | Homo sapiens | 269 | Aquaporin-1 |
| Held-out panel | ood_romk | P48048 | transporter and channel | Homo sapiens | 391 | Inward-rectifier K+ channel (ROMK) |
| Held-out panel | ood_esr1 | P03372 | transcription and DNA-binding | Homo sapiens | 595 | Estrogen receptor alpha |
| Held-out panel | ood_ar | P10275 | transcription and DNA-binding | Homo sapiens | 920 | Androgen receptor |
| Held-out panel | ood_tbp | P20226 | transcription and DNA-binding | Homo sapiens | 339 | TATA-box binding protein |
| Held-out panel | ood_jun | P05412 | transcription and DNA-binding | Homo sapiens | 331 | Transcription factor Jun |
| Held-out panel | ood_groel | P0A6F5 | chaperone and proteostasis | Escherichia coli | 548 | GroEL (60 kDa chaperonin) |
| Held-out panel | ood_hsp60 | P10809 | chaperone and proteostasis | Homo sapiens | 573 | 60 kDa heat shock protein (HSPD1) |
| Held-out panel | ood_hsc70 | P11142 | chaperone and proteostasis | Homo sapiens | 646 | Heat shock cognate 71 kDa (HSPA8) |
| Held-out panel | ood_hsp90 | P07900 | chaperone and proteostasis | Homo sapiens | 732 | HSP90-alpha (HSP90AA1) |
| Held-out panel | ood_neur | P03468 | viral | Influenza A virus | 454 | Influenza neuraminidase (N1, A/Puerto Rico/8/1934) |
| Held-out panel | ood_hivrt | P04585 | viral | Human immunodeficiency virus type 1 group M subtype B (isolate HXB2) | 560 | HIV-1 reverse transcriptase |

| Panel | Identifier | UniProt | Class | Organism | Length | Dataset or name |
|---|---|---|---|---|---|---|
| Held-out panel | ood_polio3c | P03311 | viral | Foot-and-mouth disease virus (isolate -/Spain/S8c1SantaPau/1970 serotype C) | 213 | Foot-and-mouth disease virus 3C protease |
| Allostery panel | P31016 | P31016 | signaling scaffold | Rattus norvegicus | 101 | PSD-95 PDZ3 (rat DLG4) |
| Allostery panel | P0ABQ4 | P0ABQ4 | enzyme | Escherichia coli | 159 | E. coli DHFR |
| Allostery panel | P03023 | P03023 | transcription and DNA-binding | Escherichia coli | 360 | E. coli LacI |
| Allostery panel | P69905 | P69905 | transporter and channel | Homo sapiens | 142 | Human hemoglobin alpha |
| Allostery panel | P68871 | P68871 | transporter and channel | Homo sapiens | 147 | Human hemoglobin beta |
| Allostery panel | P0A786 | P0A786 | enzyme | Escherichia coli | 311 | E. coli ATCase catalytic |
| Allostery panel | P0A7F3 | P0A7F3 | enzyme | Escherichia coli | 153 | E. coli ATCase regulatory |
| Allostery panel | P35557 | P35557 | enzyme | Homo sapiens | 465 | Human glucokinase |
| Allostery panel | P0A6Y8 | P0A6Y8 | chaperone and proteostasis | Escherichia coli | 638 | E. coli DnaK |
| Allostery panel | O15530 | O15530 | kinase and signaling | Homo sapiens | 556 | Human PDK1 |

**Table S2.** Exploratory analyses of allosteric-site enrichment, communication paths and pairwise epistasis.

| Behavior | Panel and metric | Contact-gated | Comparison | n | Assessment |
|---|---|---|---|---|---|
| Allosteric-site enrichment | Hand-curated allosteric residues, mean enrichment z and pooled enrichment ratio | z 0.98, 95 percent confidence interval −0.15 to 2.15, and pooled enrichment 1.92 times background | ungated ESM-C, z 0.95, 95 percent confidence interval 0.45 to 1.47, and pooled enrichment 1.48 times background | 9 | Modest enrichment, with no difference established on this panel (paired mean difference 0.03, 95 percent confidence interval −0.96 to 1.01, paired Wilcoxon $P = 1.0$). |
| Allosteric-site burial | Hand-curated allosteric residues against active-site residues, burial as within-protein $C\alpha$ contact-degree z | Allosteric sites less buried than active sites by 0.26 SD on the OF3 graph and 0.24 SD on the ESMFold2 graph, or 0.26 SD with the original ESMFold2 contact maps | within-protein label permutation, 20,000 permutations, $P = 0.13$ on the OF3 graph and $P = 0.14$ on an ESMFold2 graph, or $P = 0.13$ with the original ESMFold2 contact maps | 8 chains, 168 residues | Tendency in the expected direction, not established by this panel |
| Allosteric-to-active conduit | Number of chains whose sectors bridge an allosteric and an active site | On the OF3 graph, 3 of 8 chains bridged, against 0.68 expected by chance, with $P = 0.0023$. On the ESMFold2 graph, 3 of 8 bridged, against 0.67 expected, with $P = 0.0024$. With the original ESMFold2 contact maps, 3 of 8 bridged against 0.95 expected, with $P = 0.0181$ | Ungated ESM-C bridges 4 of 8 chains on the OF3 graph at $P = 2 \times 10^{-4}$ against chance, and 4 of 8 on the ESMFold2 graph at $P = 2 \times 10^{-4}$. With the original ESMFold2 contact maps, ungated ESM-C bridges 6 of 8 on the ESMFold2 graph at P below $1 \times 10^{-4}$. | 8 | Above chance on both graphs, but no advantage over the ungated baseline. The panel is small |
| Pairwise epistasis, DMS | Matched test of ProteinGym residue pairs sharing a sector versus pairs not sharing a sector, Cliff's delta | delta 0.004, 95 percent confidence interval −0.09 to 0.11 | matched for sequence separation, burial, and single-mutant sensitivity | 718 co-sector pairs, 16 assay datasets | No association detected in the matched test |
| Pairwise epistasis, double-mutant cycles | Correlation between coupling magnitude and absolute SKEMPI interaction energy | Spearman rho −0.22 | no sector-internal double-mutant pairs available, so the within-sector test was uninformative | 39 double-mutant cycles | Underpowered, indeterminate |
| Pairwise epistasis, scale of available data | Folding-stability double-mutant dataset, distinct long-range residue pairs testable per domain | 413 long-range pairs in total, with a median of one among the 189 of 479 domains containing any measurable pair | a powered sector-level test needs many independent residue pairs per domain | 189 domains with any measurable pair | Data too pair-sparse to power the test, despite more than 200,000 double-mutant measurements |

Conduit P values describe the panel-level count of bridged chains. The OF3 contact graph was used to construct the gate, whereas the ESMFold2 graph was not. The final row measures dataset coverage rather than the performance of the gated method.

**Table S3.** Means and 95 percent bootstrap confidence intervals underlying Table 1. Each interval is the percentile interval from 10,000 resamples of assay datasets and describes the precision of that method's mean. Tests of differences between methods use paired dataset-level comparisons and are reported in the main text. Within each axis, methods were compared on the same assay datasets.

| Axis | n | Method | Mean | 95 percent bootstrap confidence interval |
| --- | --- | --- | --- | --- |
| Curated functional-site enrichment z | 70 | SCA | 0.45 | 0.08 to 0.82 |
| Curated functional-site enrichment z | 70 | ESM-C Jacobian | 2.17 | 1.60 to 2.76 |
| Curated functional-site enrichment z | 70 | OpenFold3 | 0.25 | −0.18 to 0.72 |
| DMS function, odds ratio | 158 | SCA | 2.28 | 1.88 to 2.80 |
| DMS function, odds ratio | 158 | ESM-C Jacobian | 3.50 | 2.82 to 4.36 |
| DMS function, odds ratio | 158 | OpenFold3 | 2.26 | 1.95 to 2.60 |
| Structural continuity, density_z | 128 | SCA | 1.07 | 0.85 to 1.30 |
| Structural continuity, density_z | 128 | ESM-C Jacobian | 2.33 | 1.77 to 2.91 |
| Structural continuity, density_z | 128 | OpenFold3 | 4.76 | 3.98 to 5.62 |
| Long-range coevolution, coev_z_long | 194 | SCA | 9.91 | 8.10 to 11.93 |
| Long-range coevolution, coev_z_long | 194 | ESM-C Jacobian | 6.29 | 4.91 to 7.75 |
| Long-range coevolution, coev_z_long | 194 | OpenFold3 | 4.08 | 3.32 to 4.90 |
